# Genomic characterization of the interspecific ancestry of modern Japanese plum cultivars

**DOI:** 10.64898/2026.12.19.774733

**Authors:** Soichiro Nishiyama, Rachel Spaeth, Tzu-Fan Hsiang, Felipe Arredondo, Kentaro Ono, Takuya Morimoto, Yuto Kitamura, José A. Campoy, Hisayo Yamane, Ryutaro Tao, Takao Kasuga

## Abstract

Modern Japanese plum cultivars were shaped by Luther Burbank’s breeding work in California, which combined plum seedlings introduced from Japan in the late nineteenth century with diverse Asian and American *Prunus* germplasm. These cultivars, including ‘Santa Rosa’, have played an important role in plum production worldwide, but their genomic ancestry remains incompletely resolved. To investigate their genetic makeup, we generated a haplotype-resolved genome assembly of ‘Santa Rosa’, a major founder of modern cultivars, together with assemblies of three plum accessions selected for comparison: ‘Simon’ (*Prunus simonii*), ‘Myrobalan’ (*P. cerasifera*), and ‘Anderson’s Early Red’ (registered as *P. americana*). We also analyzed genome-wide variation in 115 accessions. Population structure analysis revealed that Japanese plum cultivars contained multiple genetic components, including one predominant in ‘Simon’ and many Chinese cultivars, one associated with *P. cerasifera*, and one particularly abundant in ‘Satsuma’. ‘Satsuma’ and other early cultivars contained multiple components, suggesting that genetic admixture may have preceded Burbank’s breeding work in California. In contrast, a *P. cerasifera*-associated component was detected in ‘Santa Rosa’ and many cultivars bred in the USA. The component associated with North American plum species was negligible in most Japanese plum cultivars, while two accessions registered as *P. americana* showed admixed genetic profiles. Haplotype-resolved comparisons revealed that one homologue of each ‘Santa Rosa’ chromosome closely matched ‘Simon’, including 130.9 Mb of nearly identical sequence, suggesting that ‘Simon’ was one of its parents. The opposite homologues showed regional similarities to *P. cerasifera* and ‘Anderson’s Early Red’, suggesting contributions from related genetic backgrounds. Notably, ‘Santa Rosa’ and ‘Simon’ shared the self-compatibility-associated *S*e haplotype, which has been widely used in Japanese plum breeding, together with its surrounding genomic region. These results reveal the mixed ancestry of Japanese plum, including a genetic component prominent in ‘Satsuma’, major contributions from a Simon-related lineage and *P. cerasifera*. They also provide genomic resources for tracing these contributions and informing future breeding.

## Introduction

Interspecific hybridization allows breeders to combine traits from related species and has been widely used in the genus *Prunus*, which includes apricot, Japanese apricot, plums, cherries, peach, and almond. Japanese plum, together with the hexaploid European plum (*P. domestica*), is one of the two main groups of commercially grown plums. Although Japanese plum is generally referred to as *P. salicina* Lindl., most modern cultivars are diploid hybrids of *P. salicina* with other species (Okie & Ramming, 1999; Shimada *et al*., 1999; Topp *et al*., 2012; Guerrero *et al*., 2021).

Modern Japanese plum cultivars originated largely from the breeding work of Luther Burbank in California. *Prunus salicina* originated in China and was cultivated in Japan before Japanese plum germplasm was introduced to the USA in the late nineteenth century (Huang *et al*., 2021; Wei *et al*., 2021; Hedrick, 1911). According to historical records, Japanese plum germplasm was introduced from Japan to California in the 1870s, and Burbank obtained additional Japanese plum material in the 1880s, including seedlings from which ‘Burbank’ and ‘Satsuma’ were selected (Hedrick, 1911; Howard, 1945; Karp, 2015). Burbank subsequently used these introductions and their progeny in breeding with other diploid plum species, including *P. simonii*, *P. cerasifera*, and North American species such as *P. americana* (Howard, 1945; Karp, 2015). Among his cultivars, ‘Santa Rosa’, introduced in 1906, became an important cultivar and a major ancestor of later Japanese plum cultivars (Byrne, 1989; Karp, 2015). Howard (1945) described ‘Santa Rosa’ as a complex hybrid involving *P. salicina*, *P. simonii*, and *P. americana*. However, Burbank left limited records of his crosses, and the exact parentage of many of his cultivars remains uncertain (Howard, 1945; Spaeth *et al*., 2024).

Previous studies have estimated the contributions of different species to Japanese plum cultivars using pedigree records and molecular markers. Based on pedigree records, approximately half of the genetic background of Californian cultivars was attributed to *P. salicina*, and the remainder to *P. simonii* and *P. americana* (Byrne, 1989). However, RAPD marker analyses suggested that *P. salicina*, *P. simonii*, and *P. cerasifera* were the main contributors to cultivated diploid plums (Boonprakob *et al*., 2001), and questioned the reported contribution of *P. americana* to ‘Santa Rosa’ (Boonprakob & Byrne, 2003). More recently, genotyping-by-sequencing analysis of Burbank’s cultivars suggested that the contribution of *P. simonii* had been underestimated (Spaeth *et al*., 2024). Thus, although several species have been implicated in the ancestry of modern Japanese plum cultivars, their genomic contributions remain unclear, particularly at the chromosome level. The origin of agriculturally important traits is also of interest. For example, most Japanese plum cultivars are self-incompatible, whereas ‘Santa Rosa’ is self-compatible and carries the *S*e haplotype (Beppu *et al*., 2005; Beppu *et al*., 2010; Abdallah *et al*., 2019). In *Prunus*, self-incompatibility is controlled by the *S* locus, which contains a stylar-expressed *S-RNase* gene (Yamane *et al*., 1999) and a pollen-expressed *SFB* gene (Ushijima *et al*., 2003; Tao & Iezzoni, 2010). The *S*e haplotype is associated with low *S-RNase* expression despite intact coding sequences, but its ancestral origin remains unknown (Watari *et al*., 2007).

Here we report a haplotype-resolved, chromosome-level genome assembly of ‘Santa Rosa’, together with assemblies of three accessions representing species implicated in its breeding history: ‘Simon’ (*P. simonii*), *P. cerasifera* ‘Myrobalan’, and ‘Anderson’s Early Red’, an accession registered as *P. americana*. We combined these genomes with genome-wide variation in 115 accessions of Japanese plum cultivars and related species to investigate (1) the genomic structure of cultivars from Japan, China, and the USA, (2) the ancestry of the two haplotypes of ‘Santa Rosa’, and (3) the origin of its *S* haplotypes, including the *S*e haplotype associated with self-compatibility. These analyses provide insights into the interspecific ancestry and genomic composition of modern Japanese plum cultivars.

## Materials and Methods

### Plant materials and genome sequencing

Four accessions maintained at the USDA-ARS National Clonal Germplasm Repository (Davis, CA, USA) were sequenced: ‘Santa Rosa’ (DPRU2131), ‘Simon’ (DPRU545; *P. simonii*), ‘Myrobalan’ (DPRU579; *P. cerasifera*), and ‘Anderson’s Early Red’ (DPRU843). ‘Anderson’s Early Red’ was registered as *P. americana* and initially selected as a representative of this species. However, its genetic profile differed from those of the North American species references (see Results). We therefore refer to it by its cultivar name rather than as *P. americana*. High-molecular-weight DNA was extracted from young buds. HiFi reads were obtained from barcoded libraries sequenced together in one SMRT Cell using a PacBio Revio system. Reads with a predicted accuracy of at least 99% were used for assembly. The sequencing yields were 27.4 Gb for ‘Santa Rosa’ (1,799,326 reads; mean length 15.2 kb), 23.5 Gb for ‘Simon’, 24.3 Gb for ‘Myrobalan’, and 22.6 Gb for ‘Anderson’s Early Red’. The accessions used for population-genomic analyses, together with their origins and sequence data sources, are listed in Supplementary Dataset 1.

### Genome assembly

HiFi reads were assembled using hifiasm v0.19.9 (Cheng *et al*., 2021) with the option -D 10 to facilitate the assembly of repetitive regions. For ‘Santa Rosa’, two haplotype-resolved contig sets were obtained. For the other three accessions, primary contigs were used. Contigs were scaffolded into eight pseudochromosomes using RagTag v2.1.0 (Alonge *et al*., 2022) with the peach genome v2.0 (Verde *et al*., 2017) as a reference. Gaps of 100 Ns were inserted between adjacent contigs, and chromosomes were numbered according to the peach reference.

Because HiFi-based phasing and reference-guided scaffolding do not guarantee chromosome-wide haplotype continuity, we examined the two ‘Santa Rosa’ haplotypes using GRAS-Di genotype data from ‘Santa Rosa’, ‘Sordum’, and 14 of their F1 progeny. One F1 individual from this cross had previously been genotyped by GRAS-Di as a cross-pollination control (Ono *et al*., 2022). We also used genotype data from three closely related cultivars, ‘Taiyo’, ‘Angeleno’, and ‘Fortune’ (see Results). At sites heterozygous in ‘Santa Rosa’ and homozygous in the other parent or a related cultivar, we examined allele sharing with the two assembled haplotypes. The results were plotted in 1-Mb bins along each chromosome. Based on these patterns, three haplotype switch positions were identified on chromosomes 1, 5, and 6, and the corresponding segments were exchanged between hap1 and hap2. The switch positions were set at scaffold junctions on chromosome 6 and within identical sequences shared by the two haplotypes on chromosomes 1 (5.5 kb) and 5 (22.7 kb). On chromosome 5, a 30.2-kb overlap between adjacent hap2 contigs was also removed. Finally, organelle-derived sequences were removed from the nuclear assemblies, together with 272 unplaced contigs (26.3 Mb) of ‘Simon’ identified as potential mite contamination. The pseudochromosomes were not affected by this step. The final assemblies were designated genome v1.0.

### Genome annotation

Interspersed repeats and low-complexity sequences were identified in the five assemblies before organelle-like contig separation using EDTA v2.3.0 (Ou *et al*., 2019) and RepeatModeler2 v2.0.8 (Flynn *et al*., 2020). Consensus sequences from both programs were combined after removing sequences classified as rRNA, tRNA, or snRNA. Each assembly was then soft-masked using RepeatMasker v4.2.3 with the combined repeat library (parameters: -e rmblast, -xsmall, and -gff).

Transcript evidence comprised 38 publicly available RNA-seq libraries from various tissues of *Prunus* species (Supplementary Dataset 2; Zhang *et al*., 2012; Hsiang *et al*., 2024; Liu *et al*., 2020; Fang *et al*., 2022; Farcuh *et al*., 2017; Vangelisti *et al*., 2020; Fang et al., 2021; Huang et al., 2025). Six RNA-seq libraries of ‘Santa Rosa’ generated in this study were also included, representing reproductive bud, vegetative bud, flower, leaf, fruit, and bark (Supplementary Dataset 2). Reads were aligned to each assembly using HISAT2 version 2.2.1 (Kim *et al*., 2019). Protein evidence comprised proteins from the two haplotype assemblies of *P. armeniaca* accession KZ150 (Blanchard *et al*., 2026), *P. persica* ‘Lovell’ 2D v3.0 (Gottschalk *et al*., 2026), and *P. salicina* ‘Sanyueli’ (Fang *et al*., 2022). Gene models were predicted using BRAKER3 v3.0.8 (Gabriel *et al*., 2024) in ETP mode with the soft-masked assemblies, RNA-seq alignments, and protein sequences.

Predicted gene models were filtered for incomplete structures and internal stop codons. Incomplete models within contigs were excluded, whereas those at contig ends were retained as partial models. We manually examined 122 flagged models and one additional model based on gene structures, overlaps with other models, BLASTP (Camacho *et al*., 2009) searches against peach and predicted proteins from the other plum assemblies generated in this study, and miniprot (Li, 2023) alignments of peach proteins. Of these 123 models, 48 were retained as partial, 12 were corrected or added, and 63 were excluded. Five additional *S*-locus genes with complete open reading frames were added: *SFB* and *S-RNase* of ‘Santa Rosa’ hap1, and *S-RNase* of ‘Simon’, ‘Myrobalan’, and ‘Anderson’s Early Red’. Gene models on the separated organelle-like contigs and models encoding proteins shorter than 30 amino acids without supporting evidence were also removed. The final annotation contained 23,309–28,469 protein-coding genes per assembly (version a1; Table 1). For each gene, the longest protein isoform was selected as the representative. Genes without eligible isoforms were retained in the annotation but excluded from the representative-protein set (Supplementary Table S1).

**Table 1.** Assembly and annotation statistics of the five genome assemblies generated in this study and of two public *Prunus* genomes.

| **Metric** | **‘Santa Rosa’ hap1** | **‘Santa Rosa’ hap2** | ***P. simonii* ‘Simon’** | ***P. cerasifera* ‘Myrobalan’** | **‘Anderson’s Early Red’ (DPRU843)** | ***P. salicina* ‘Sanyueli’** | ***P. persica* ‘Lovell’** |
|---|---|---|---|---|---|---|---|
| Genome release | v1.0.a1 | v1.0.a1 | v1.0.a1 | v1.0.a1 | v1.0.a1 | v2.0 | v2.0.a1 |
| Haplotype / phase | hap1 | hap2 | unphased | unphased | unphased | unphased | unphased |
| **Genome assembly** |  |  |  |  |  |  |  |
| Total assembly length (Mb) | 276.98 | 271.98 | 288.85 | 278.74 | 281.88 | 284.21 | 227.41 |
| Number of sequences | 251 | 82 | 242 | 344 | 391 | 75 | 191 |
| Scaffold N50 (Mb) | 32.68 | 32.08 | 34.51 | 31.69 | 31.75 | 32.32 | 27.37 |
| Contig N50 (Mb) | 25.46 | 27.23 | 27.28 | 25.88 | 30.62 | 1.78 | 0.26 |
| Number of contigs | 256 | 86 | 247 | 347 | 392 | 272 | 2,530 |
| Gaps | 5 | 4 | 5 | 3 | 1 | 197 | 2,339 |
| GC content (%) | 38.53 | 38.38 | 38.52 | 38.79 | 38.74 | 37.76 | 37.51 |
| Chromosome-assigned length (Chr01–08; Mb) | 258.71 | 262.61 | 271.57 | 256.32 | 255.97 | 274.42 | 225.69 |
| Chromosome-assigned fraction (%) | 93.40 | 96.55 | 94.02 | 91.96 | 90.81 | 96.56 | 99.25 |
| **Assembly quality assessment** |  |  |  |  |  |  |  |
| Genome BUSCO (%) | 99.2 | 99.4 | 99.4 | 99.4 | 99.3 | 98.5 | 99.3 |
| Merqury QV | 61.6 | 68.1 | 60.6 | 60.7 | 60.0 | n/a | n/a |
| Merqury *k*-mer completeness (%) | 77.94 | 78.22 | 87.25 | 88.84 | 78.36 | n/a | n/a |
| **Repeat annotation** |  |  |  |  |  |  |  |
| Repeat-masked sequence (%) | 51.35 | 52.17 | 56.36 | 54.91 | 54.79 | n/a | n/a |
| **Gene annotation** |  |  |  |  |  |  |  |
| Protein-coding genes | 27,719 | 28,469 | 23,309 | 26,041 | 26,184 | 24,447 | 26,873 |
| Protein BUSCO (%) | 98.7 | 98.6 | 97.8 | 98.7 | 98.4 | 87.1 | 98.8 |

Statistics for published genomes were recalculated from sequence and annotation files using consistent criteria. Contigs were defined by splitting scaffolds at runs of Ns. All assembly gaps introduced in this study were 100 Ns long. The chromosome-assigned fraction was calculated as the total length of pseudochromosomes 1–8 (including gaps) divided by the assembly length. Genome and protein BUSCO completeness were assessed using the 2,326 genes in eudicots\_odb10. n/a, not applicable. The public references are ‘Sanyueli’ (Liu *et al.*, 2020) and ‘Lovell’ (Verde *et al.*, 2017).

### Assembly statistics and quality assessment

Assembly and annotation statistics were calculated directly from the sequence and annotation files for the five assemblies and two public references, *P. salicina* ‘Sanyueli’ v2.0 (Liu *et al*., 2020) and *P. persica* ‘Lovell’ (assembly v2.0 and annotation v2.1) (Verde *et al*., 2017). The same criteria were applied where applicable, rather than using the values reported in the original publications. Contig statistics were calculated by splitting scaffolds at runs of Ns. Gene-space completeness was assessed using BUSCO v6.1.0 (Manni *et al*., 2021) with the eudicots_odb10 dataset, in genome mode using miniprot as the gene predictor and in protein mode using the representative proteins. Consensus quality (QV) and *k*-mer completeness were estimated using Merqury (Rhie *et al*., 2020) with 19-mers generated from the HiFi reads of each accession using meryl v1.4.2. For ‘Santa Rosa’, the two haplotypes were evaluated separately and together.

### Comparison of assemblies

Whole-genome alignments against the eight chromosomes of the peach genome (Verde *et al*., 2017) were performed using nucmer in MUMmer4 (Marçais *et al*., 2018) (parameters: -l 100 -c 500). The alignments were filtered using delta-filter -1 to retain one-to-one alignments, and alignments of at least 1 kb were plotted (Supplementary Fig. S1). Gene-order synteny was analyzed using the MCscan pipeline in JCVI v1.6.7 (Tang *et al*., 2024) and LAST v1654 (Kiełbasa *et al*., 2011) with the coding sequences of representative isoforms (C-score ≥ 0.99; at least four anchors per block). For visualization, we retained only blocks spanning at least 30 genes in both genomes. For the overview of the two ‘Santa Rosa’ haplotypes, gene density and GC content were calculated in non-overlapping 500-kb windows. Each gene was counted in the window containing its midpoint.

### Resequencing data and variant calling

We analyzed whole-genome sequencing data from 115 accessions (Supplementary Dataset 1). Nineteen accessions were sequenced in this study: 12 accessions maintained at the USDA-ARS National Clonal Germplasm Repository (Davis, CA, USA), including ‘Santa Rosa’, ‘Simon’, ‘Anderson’s Early Red’, and accessions of *P. cerasifera*, *P. americana*, *P. hortulana*, and *P. rivularis*; and seven cultivars and plumcots maintained in Japan, including ‘Sordum’, ‘Karali’, ‘Taiyo’, ‘Kiyou’, and ‘Oishi-wase’ (Supplementary Dataset 1). Data for the remaining 96 accessions were obtained from public archives. Run accession numbers and data sources are listed in Supplementary Dataset 1. The panel included 81 Japanese plum cultivars, eight *P. cerasifera* accessions, five North American plum accessions (*P. americana*, *P. hortulana*, and *P. rivularis*), nine apricot (*P. armeniaca*) accessions, and other related plums and plumcots. The nine apricot accessions were used as outgroups, with three selected from each of three genetic groups identified in a preliminary analysis using published data (Groppi *et al*., 2021; Zhang *et al*., 2023). We distinguished the taxonomic names recorded in the source data (reported taxon) from the classification used in this study. Here, Japanese plum cultivars (jpl) include cultivated *P. salicina* and its hybrids with other diploid plum species, regardless of their country of origin. ‘Simon’ was registered as *P. simonii* but was not treated as an independent species reference because our analyses did not distinguish it from Japanese plum cultivars (see Results).

Short reads were processed using fastp (Chen *et al*., 2018) and mapped to the unscaffolded ‘Santa Rosa’ hap1 contigs using BWA-MEM (Li, 2013). HiFi reads of ‘Santa Rosa’ were mapped to the same reference using minimap2 (Li, 2018). Alignments with mapping quality below 20 were removed using SAMtools (Danecek *et al*., 2021). For 32 accessions from public datasets with large amounts of sequencing data, reads were subsampled to 11.2 Gb per accession (approximately 40× coverage) before mapping. To reduce computational time, genotyping was performed using freebayes v0.9.21 (Garrison & Marth, 2012) by providing a predefined set of variant sites and alleles identified from an initial dataset of 290 *Prunus* individuals. The variant set contained 4,819,802 records after filtering for a missing rate ≤ 0.5 and minor allele frequency ≥ 0.01. Genotypes were called separately for each contig and merged using BCFtools v1.11 (Danecek *et al*., 2021). Genotypes with read depth below 10 were set to missing using VCFtools v0.1.16 (Danecek *et al*., 2011).

### Population structure

For population structure analysis, we retained biallelic, polymorphic SNPs genotyped in at least 80% of the 106 plum and plumcot accessions and 80% of the nine apricot accessions. No additional minor allele frequency filter was applied. SNPs were pruned for linkage disequilibrium using PLINK v1.9 (--indep 50 5 2) (Chang *et al*., 2015) and further thinned to a minimum spacing of 10 kb, resulting in 16,383 SNPs. STRUCTURE v2.3.4 (Pritchard *et al*., 2000; Falush *et al*., 2003) was run under the admixture model for *K* = 1–10, using 100,000 iterations after a burn-in of 10,000. Five independent runs were performed for each *K*. For *K* = 3, 4, 6, and 7, five additional runs were performed because the results varied among runs. The analysis was also performed using the same SNPs after excluding the nine apricot accessions (106 accessions). The consistency of STRUCTURE results was evaluated across independent runs using cosine similarity of membership coefficients (*Q*); runs were grouped into the same solution when all matched pairs of components had a cosine similarity of at least 0.95. For each *K*, the mean *Q* values of the largest group of similar runs were used. Δ*K* (Evanno *et al*., 2005) was calculated from the first five runs for each *K*.

### Heterozygous variant density

To examine admixture using the distribution of heterozygosity across genomic windows (Wu *et al*., 2018), we compared 44 accessions with Illumina data selected based on the STRUCTURE results. Variants were called jointly using freebayes v0.9.21 without restriction to predefined variant sites. Heterozygous SNPs were defined as biallelic sites with genotype quality ≥ 20, read depth between 0.5 and 2.0 times the median depth of each accession, and alternative-allele fraction between 0.25 and 0.75. Callable bases were defined by base quality ≥ 20, mapping quality ≥ 20, and the same depth criteria. Heterozygous SNPs per callable megabase were calculated in non-overlapping 200-kb windows of the hap1 contigs. We compared 1,012 windows in which at least 30% of the bases were callable in each of the 44 accessions. The median and 95th percentile across all windows of the 14 low-admixture reference accessions were used as reference values.

### Organelle genomes and phylogeny

The chloroplast and mitochondrial genomes of ‘Santa Rosa’ were assembled from HiFi reads using Oatk v1.0 (Zhou *et al*., 2025). For each of the 115 accessions, reads mapped to these organelle genomes were extracted and remapped together with the eight nuclear chromosomes of ‘Santa Rosa’ hap1 as decoy sequences, using BWA-MEM v0.7.17 for short reads and minimap2 v2.30 for HiFi reads. Haploid genotypes were called for each organelle using BCFtools v1.11 with minimum base and mapping qualities of 20. Consensus sequences were generated from sites with depth ≥ 10 and unambiguous genotypes, with other sites treated as missing.

The chloroplast alignment included the large and small single-copy regions, excluding the inverted repeats. Mitochondrial regions unsuitable for read mapping were excluded. For both alignments, columns containing insertions or deletions or with data from fewer than 95% of accessions were removed. Accessions with less than 80% usable sites were also excluded. Maximum-likelihood phylogenetic trees were constructed using IQ-TREE v2.4.0 (Minh *et al*., 2020) with substitution models selected by ModelFinder (Kalyaanamoorthy *et al*., 2017) (K3Pu+F+I for chloroplasts and TVM+F+I for mitochondria). Branch support was assessed using 1,000 SH-aLRT (Guindon *et al*., 2010) and 1,000 bootstrap replicates (Hoang *et al*., 2018).

### Search for close relatives of ‘Santa Rosa’

To identify close relatives of ‘Santa Rosa’, we used 244,013 biallelic SNPs genotyped in at least 80% of the 106 plum and plumcot accessions and pruned for linkage disequilibrium using PLINK (--indep 50 5 2). For each pair of accessions, we calculated the proportion of SNPs with opposing homozygous genotypes (Mendelian errors, ME), which are inconsistent with parent–offspring relationships (Muranty *et al*., 2020). Clonal duplicates were represented by a single accession. The triploid ‘Kiyou’ and two accessions (‘Xingyikongxinli’ and ZL) with allele ratios inconsistent with diploid genotypes were excluded, leaving 102 accessions for comparison with ‘Santa Rosa’.

### Local sequence affinity of the ‘Santa Rosa’ haplotypes

To assess local sequence similarity, the hap1 and hap2 contigs of ‘Santa Rosa’ were aligned to nine reference assemblies using minimap2 (-x asm20). The references included two haplotype assemblies each of ‘Simon’, ‘Anderson’s Early Red’, and ‘Myrobalan’, and single assemblies of *P. cerasifera* ‘Atropurpurea’ (Li *et al*., 2025) and Japanese plum cultivars ‘Sanyueli’ (Liu *et al*., 2020) and ‘Zhongli No. 6’ (Huang *et al*., 2021). The three newly assembled accessions were represented by hifiasm contigs before scaffolding. These references were classified into four groups: “Simon”, “Anderson’s Early Red”, “*P. cerasifera*”, and “Japanese plum”.

For each 100-kb window of ‘Santa Rosa’, sequence divergence was calculated against each of the nine reference genomes using one-to-one alignments. Divergence was defined as the gap-compressed per-base sequence divergence reported by minimap2 (de tag). When multiple alignment blocks were present, divergence values were averaged with weights based on the number of aligned bases contributed by each block within the paired-callable intervals of the window. Each window was assigned to the reference group with the lowest sequence divergence if at least 10% of the window aligned to each of the nine reference genomes. Windows not meeting this criterion or with tied minimum divergence values were left unassigned. Window coordinates were transferred to the final assembly using the scaffolding and phase-correction maps.

The two ‘Simon’ haplotypes were also compared separately. In regions where both ‘Simon’ haplotypes aligned one-to-one with a ‘Santa Rosa’ haplotype, an interval was assigned to one ‘Simon’ haplotype if its divergence was <0.001 and at least 0.002 lower than that of the other haplotype. Other intervals were classified as ambiguous.

### Analysis of the *S* locus

*S-RNase* and *SFB* genes were identified in each assembly using BLAST searches with published *Prunus S-RNase*, *SFB*, and *SLFL* sequences, and minimap2 alignments of known coding sequences. The reference sequences included the *S*c and *S*e sequences reported by Watari et al. (2007). Allele names and synonyms follow Hedhly *et al*. (2023). For comparative analysis, the *S* locus and 1-Mb flanking regions of each ‘Santa Rosa’ haplotype were aligned using minimap2 (-x asm20) against 12 assemblies: two haplotype-resolved contig sets and the final assembly of each of ‘Simon’, ‘Myrobalan’, and ‘Anderson’s Early Red’, and the public assemblies of ‘Atropurpurea’, ‘Sanyueli’, and ‘Zhongli No. 6’. Sequence identity was calculated as the proportion of matching bases among matching and mismatching positions, excluding insertions and deletions. Coding sequences were aligned by codon based on protein sequence alignments generated using MAFFT L-INS-i (Katoh & Standley, 2013).

## Results

### Genome assembly of ‘Santa Rosa’ and three related accessions

We assembled two haplotypes of ‘Santa Rosa’ and the genomes of three related accessions: ‘Simon’ (registered as *P. simonii*), ‘Myrobalan’ (*P. cerasifera*) and ‘Anderson’s Early Red’ (registered as *P. americana*) (Table 1; Supplementary Table S1). The two ‘Santa Rosa’ haplotypes were 277.0 and 272.0 Mb, with contig N50 values of 25.5 and 27.2 Mb, respectively. Their eight pseudochromosomes contained 93.4% and 96.6% of the assembled sequences, with only five and four gaps, respectively. The other three assemblies were 278.7–288.8 Mb, with contig N50 values of 25.9–30.6 Mb (Table 1).

All five assemblies showed high BUSCO completeness (99.2–99.4%) and consensus quality (QV 60.0–68.1) (Table 1; Supplementary Fig. S2). The two ‘Santa Rosa’ haplotypes together contained 99.25% of the read *k*-mers (Supplementary Fig. S3). Haplotype switches on chromosomes 1, 5 and 6 were corrected using segregation data (see Materials and methods). Repeats accounted for 51.4–56.4% of the assemblies. Gene annotation identified 27,719 and 28,469 protein-coding genes in ‘Santa Rosa’ hap1 and hap2, respectively, and 23,309–26,184 genes in the other assemblies, with protein BUSCO completeness of 97.8–98.7% (Table 1).

The two ‘Santa Rosa’ haplotypes showed largely conserved gene order with each other and with the genomes of *P. salicina* ‘Sanyueli’ and the peach reference (Fig. 1). Between the two haplotypes, we identified 21,480 gene pairs in regions of conserved gene order, involving 80.1% of the analyzed genes on hap1 pseudochromosomes. Similar 1:1 synteny was observed between ‘Santa Rosa’ and the other three assemblies (Supplementary Fig. S4). The *S* locus was identified on chromosome 6, with *S*e on hap1 and *S*c on hap2 (Fig. 1a), consistent with the reported genotype of ‘Santa Rosa’ (Watari *et al*., 2007; Hedhly *et al*., 2023).

**Fig. 1.**
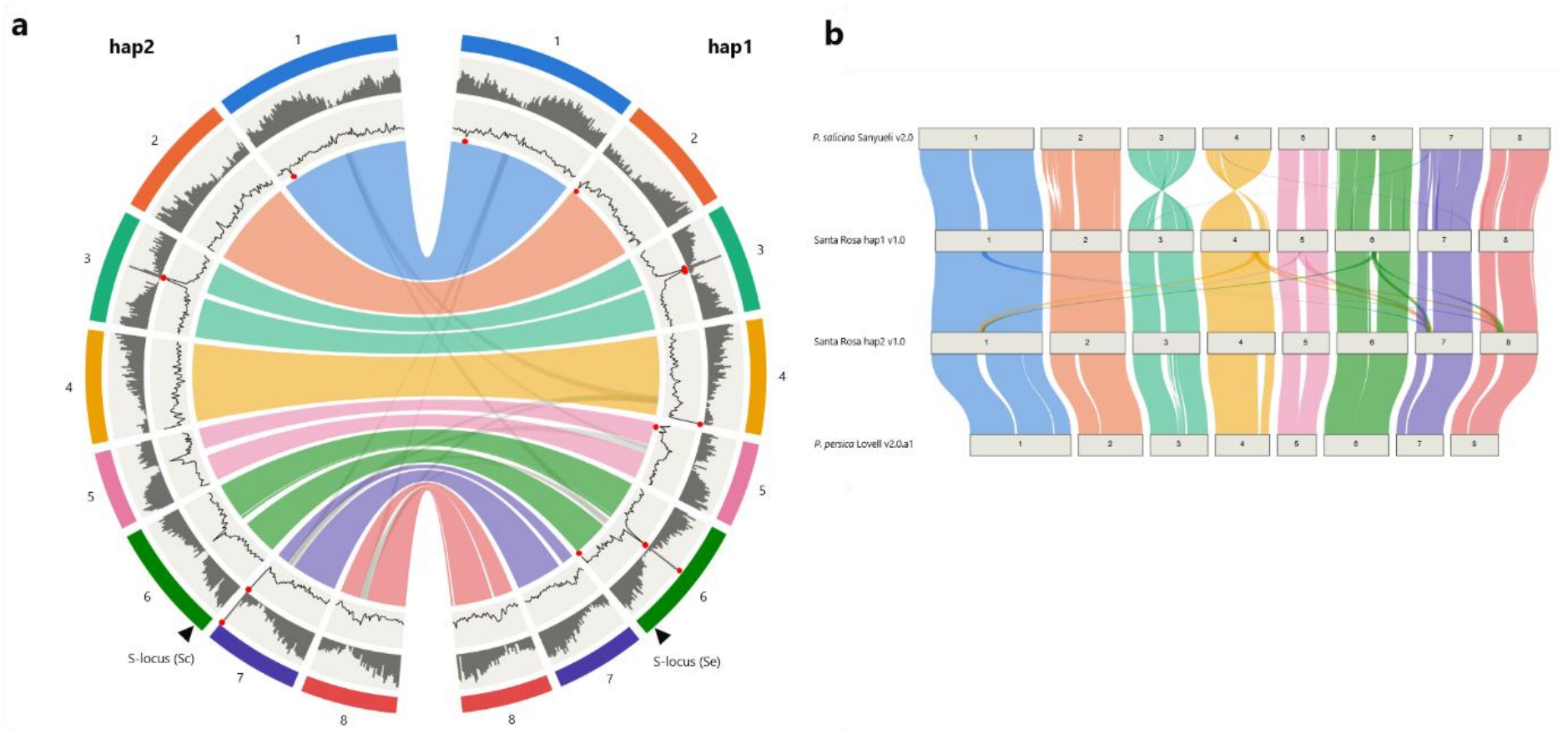
Haplotype-resolved genome of ‘Santa Rosa’. (**a**) Overview of hap1 (right) and hap2 (left), showing pseudochromosomes 1–8. From the outside to inside, tracks indicate pseudochromosomes, gene density (genes/Mb), and GC content, calculated in 500-kb windows. Dots indicate values outside the plotted ranges (0–250 genes/Mb and 35–46% GC). Ribbons indicate syntenic blocks of ≥30 genes. Triangles mark the *S* locus (*S*e on hap1 and *S*c on hap2 of chromosome 6). Unplaced sequences and repeats are not shown. (**b**) Gene-order synteny among *P. salicina* ‘Sanyueli’ v2.0, ‘Santa Rosa’ hap1 and hap2, and *P. persica* ‘Lovell’ v2.0.a1. Boxes represent pseudochromosomes 1–8, and ribbons indicate syntenic blocks of ≥30 genes between adjacent genomes.

### Admixed genetic background of Japanese plum cultivars

To characterize the population structure of Japanese plum cultivars and related species, we analyzed 16,383 SNPs from 115 accessions using STRUCTURE (Fig. 2a; Supplementary Dataset 1). At *K* = 2, one component was predominant in apricot, *P. cerasifera*, and North American plum species, and the other in ‘Simon’ and Japanese plum cultivars. At higher *K*, additional components were distinguished in *P. cerasifera* (*K* = 3), a group of Chinese cultivars (*K* = 4), and ‘Satsuma’ and ‘Sordum’ (*K* = 5) (Fig. 2a; Supplementary Fig. S5). The highest Δ*K* was observed at *K* = 2 (Supplementary Fig. S6), and the results at *K* = 2 and 5 were reproducible among runs. We used a solution at *K* = 6 that further separated North American plums from apricot (Fig. 2b), because this allowed us to distinguish the genetic component associated with North American plum species. Although this solution was obtained in five of ten runs, the estimated proportions in Japanese plum cultivars were similar among alternative solutions (Supplementary Fig. S7). A comparable solution was obtained in eight of ten runs when apricot accessions were excluded (Supplementary Fig. S5).

**Fig. 2.**
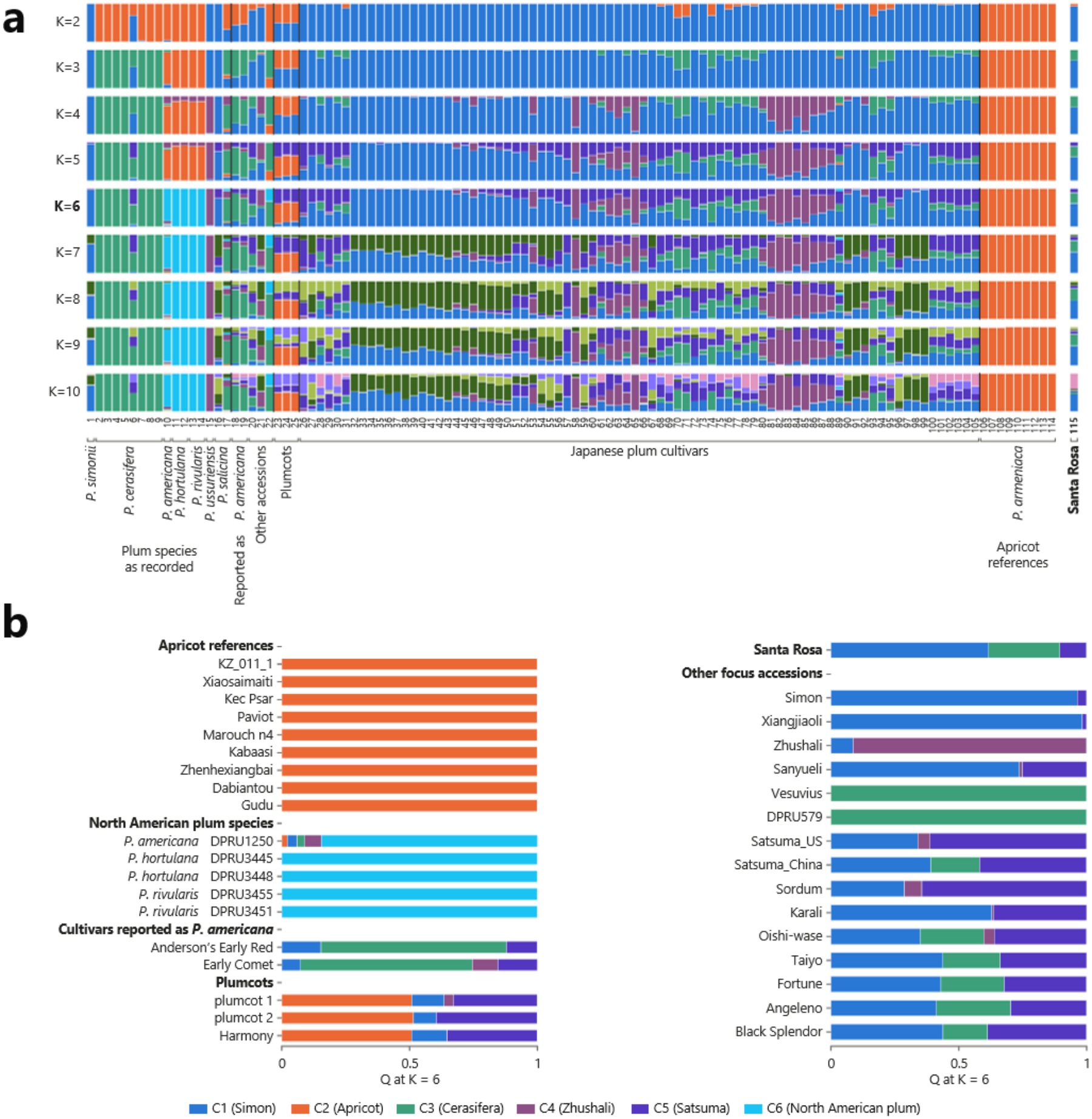
Population structure of 115 accessions. (**a**) STRUCTURE analysis of 16,383 SNPs at *K* = 2–10. Each bar represents one accession, ordered by reported taxon and the classification used in this study, with accession numbers corresponding to Supplementary Dataset 1. Bars show mean membership coefficients (*Q*) from the most frequent solution among five or ten runs per *K* (see Materials and Methods). (**b**) Membership coefficients at *K* = 6 for 35 selected accessions from (a). Components were designated C1, Simon-associated; C2, apricot-associated; C3, cerasifera-associated; C4, Zhushali-associated; C5, Satsuma-associated; and C6, North American plum-associated.

At *K* = 6, the predominant component of ‘Simon’ (C1 in Fig. 2; *Q* = 0.963), registered as *P. simonii*, was also predominant in many Chinese cultivars, including 15 with *Q* ≥ 0.95. We refer to this as the Simon-associated component. The cerasifera-associated component (C3) accounted for 0.99–1.00 in seven of eight *P. cerasifera* accessions, whereas the North American plum-associated component (C6) accounted for at least 0.84 in all five North American species accessions.

Most Japanese plum cultivars bred in the USA showed admixture of three major components. ‘Santa Rosa’ had Simon-associated (C1; 0.616), cerasifera-associated (C3; 0.279), and Satsuma-associated (C5; 0.104) components. Similar combinations were observed in ‘Fortune’, ‘Angeleno’, and ‘Black Splendor’, although the Satsuma-associated component was higher (0.30–0.39). This component was most abundant in ‘Sordum’ (0.645) and Satsuma_US (0.612), both of which also had substantial Simon-associated components (0.287 and 0.340, respectively). Thus, the present-day accessions of ‘Satsuma’ and ‘Sordum’ showed admixture of these two components. ‘Satsuma’ was selected from seedlings imported from Japan by Burbank in 1885 (Howard, 1945), suggesting that the introduced Japanese material may already have had an admixed genetic background. The cerasifera-associated component was absent from ‘Sordum’, Satsuma_US, and ‘Karali’, but was present in ‘Santa Rosa’ and many other cultivars.

The North American plum-associated component (C6) was negligible in ‘Santa Rosa’ (*Q* = 0.000) and did not exceed 0.070 in any of the 81 Japanese plum cultivars. ‘Anderson’s Early Red’ and ‘Early Comet’, both registered as *P. americana*, also lacked this component. Instead, their profiles were admixed and dominated by the cerasifera-associated component (0.725 and 0.672), resembling those of admixed Japanese plum cultivars rather than the sampled North American species. The three plumcots had substantial apricot-associated components (C2; 0.51–0.52), whereas this component was absent from ‘Santa Rosa’.

Organelle genome phylogenies showed different relationships from the nuclear population structure. In the chloroplast tree, ‘Santa Rosa’ clustered with 29 accessions, including Satsuma_US, ‘Sordum’, ‘Karali’, and several Chinese cultivars, with no more than one sequence difference from ‘Santa Rosa’ (Fig. 3; Supplementary Fig. S8). The mitochondrial tree supported a broader group containing these accessions (Supplementary Fig. S9). In contrast, ‘Simon’ and ‘Anderson’s Early Red’ were outside these groups in both trees.

**Fig. 3.**
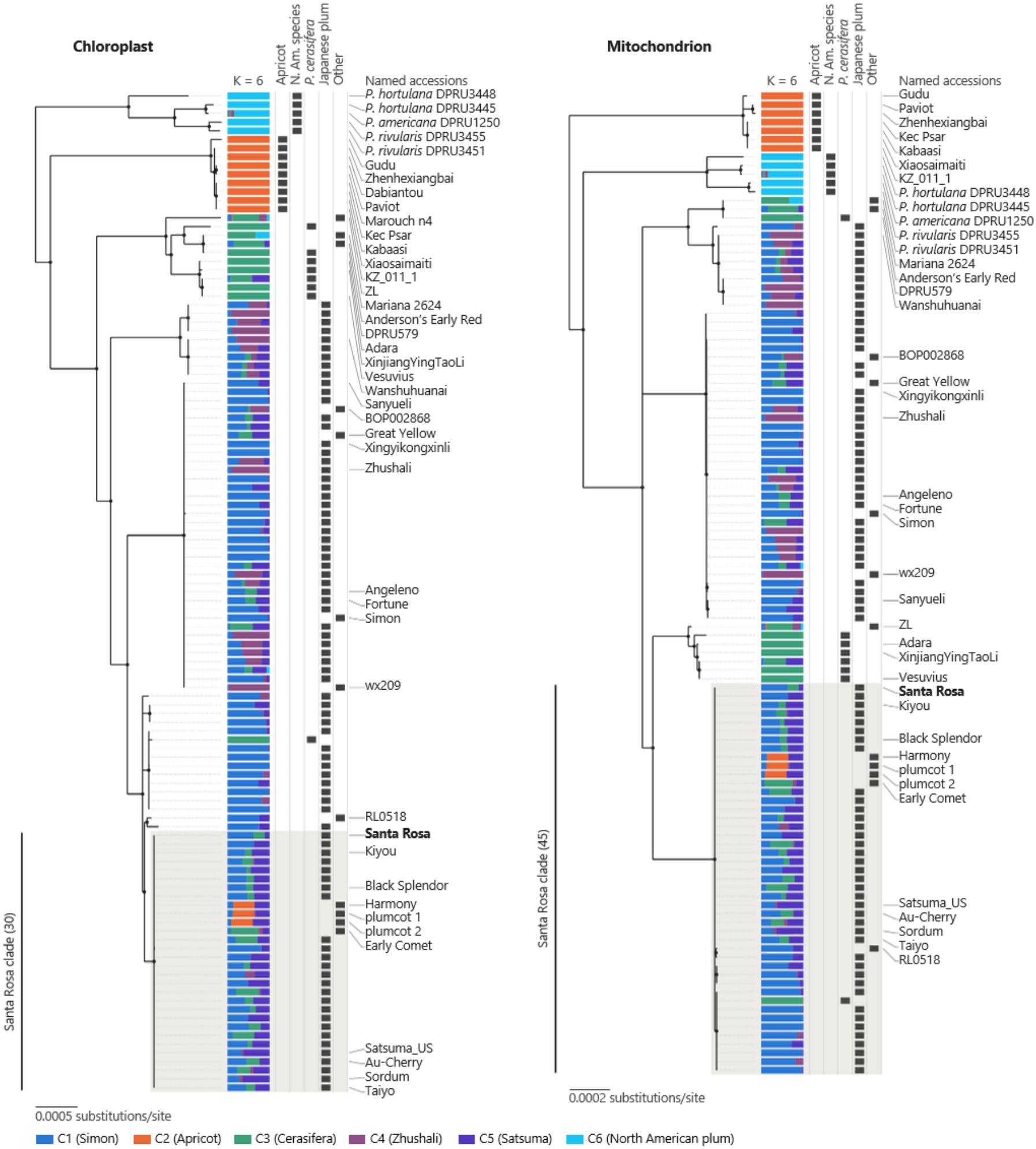
Chloroplast and mitochondrial phylogenies. Maximum-likelihood phylogenies of chloroplast (left; 115 accessions, 94,941 sites) and mitochondrial genomes (right; 113 accessions, 323,083 sites). Branches with SH-aLRT < 80% or ultrafast bootstrap < 95% were collapsed, and dots indicate supported nodes. Bars show *Q* at *K* = 6 from Fig. 2, and squares indicate accession groups. Full accession names are provided in Supplementary Figs. S8 and S9. Scale bars indicate substitutions per site.

To further examine admixture, we compared heterozygosity distributions across genomic windows (Fig. 4). The low-admixture *P. salicina* and *P. cerasifera* references and ‘Simon’ showed similar levels of heterozygosity. In contrast, ‘Santa Rosa’ had approximately 1.5-fold higher median heterozygosity, with 33% of its windows exceeding the 95th percentile of the reference windows. ‘Santa Rosa’ and the two ‘Satsuma’ accessions showed broad distributions with multiple peaks, consistent with genomic contributions from differentiated ancestral lineages. ‘Karali’ also showed a broad distribution, although its median was similar to those of the low-admixture references. These patterns were consistent with the admixture suggested by the STRUCTURE analysis.

**Fig. 4.**
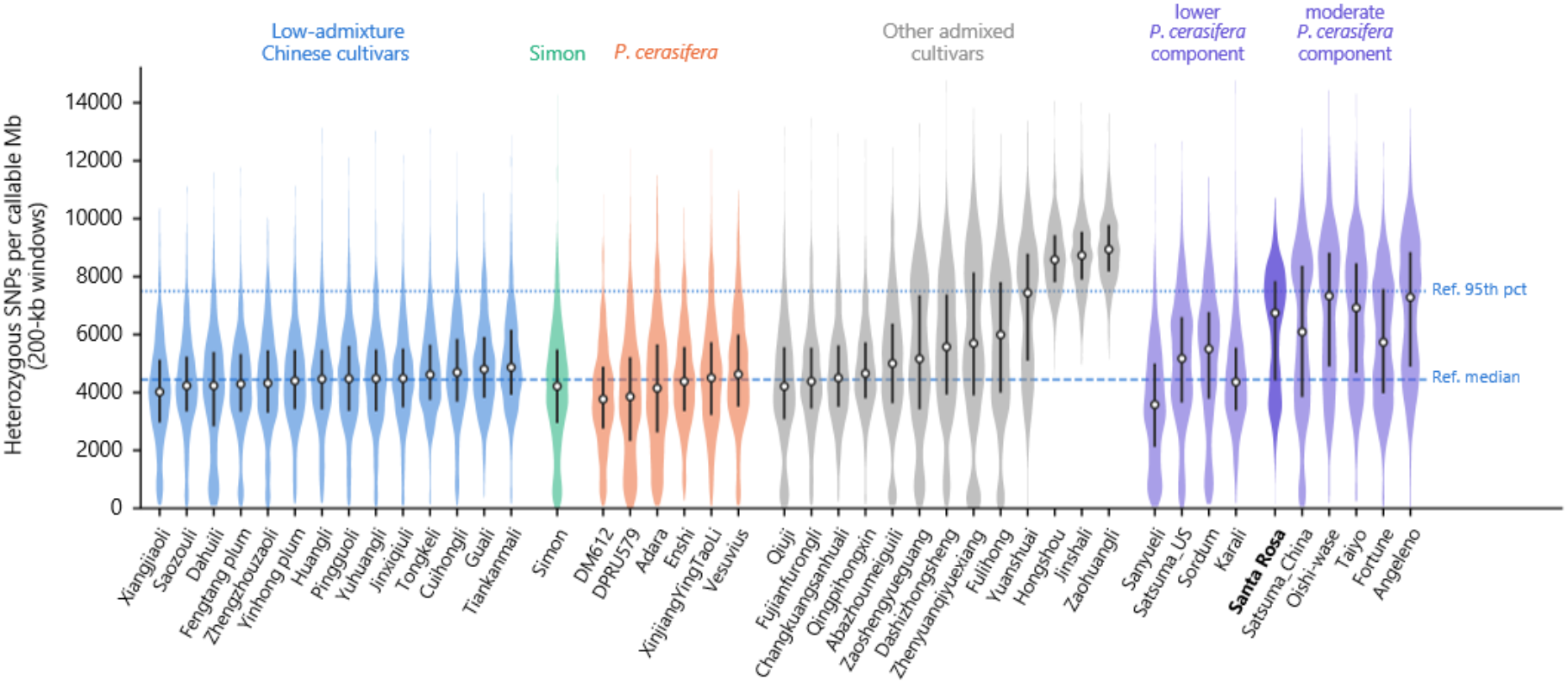
Heterozygosity of ‘Santa Rosa’ and reference accessions. Violin plots show the distributions of heterozygous SNPs per callable megabase in 1,012 non-overlapping 200-kb windows with ≥30% callable bases in all 44 accessions. Points and bars indicate medians and interquartile ranges, respectively. Groups were defined based on STRUCTURE results (Fig. 2). Selected cultivars discussed in the main text are highlighted in purple. Dashed and dotted lines indicate the median and 95th percentile of the windows from low-admixture references, respectively.

### One homologue of each ‘Santa Rosa’ chromosome matches ‘Simon’

The parentage of ‘Santa Rosa’ is unknown (Howard, 1945). We searched for close relatives among 102 accessions using the proportion of SNPs with opposing homozygous genotypes, which is expected to be nearly zero between parents and offspring (Fig. 5). Four accessions showed markedly lower values than the others: ‘Fortune’, ‘Angeleno’, ‘Simon’, and ‘Taiyo’.

**Fig. 5.**
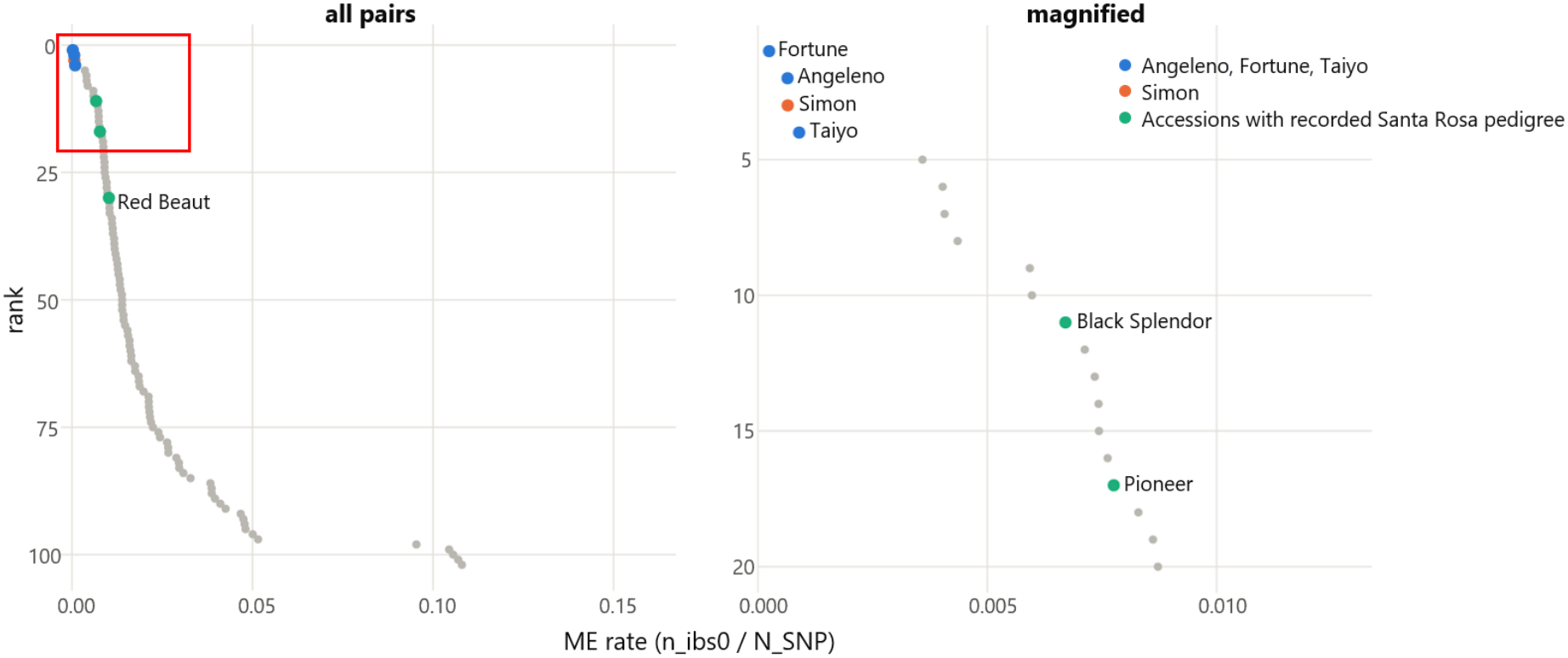
Close relatives of ‘Santa Rosa’. Mendelian error (ME) rates between ‘Santa Rosa’ and 102 accessions, calculated as the number of SNPs with opposing homozygous genotypes (n_ibs0) divided by the number of jointly genotyped SNPs (N_SNP; 244,013 SNPs before pairwise filtering). Left, all accessions; right, top 20 (red box). Blue, ‘Fortune’, ‘Angeleno’ and ‘Taiyo’; orange, ‘Simon’; green, cultivars with ‘Santa Rosa’ in their recorded pedigrees (Nicolás-Almansa *et al*., 2026); grey, other accessions.

Historical records suggest that ‘Simon’ is the most plausible parental candidate among these four accessions (Table 2). ‘Fortune’ originated from a cross made in 1967 between selections descended from ‘Santa Rosa’ (Ramming & Tanner, 1993). ‘Angeleno’, for which a plant patent was filed in 1966, is recorded as an open-pollinated seedling of ‘Queen Ann’ (‘Gaviota’ × ‘Eldorado’) (Garabedian, 1967; Ramming & Tanner, 1993). ‘Taiyo’ is a large-fruited cultivar discovered in Japan and named in 1969. Based on these recorded histories, we excluded these three cultivars as parental candidates (Table 2). In contrast, ‘Simon’ was introduced from China to France in 1867 and was available in the USA by 1881 (Hedrick, 1911), before ‘Santa Rosa’ was developed.

**Table 2.** Historical records of the four accessions with the lowest Mendelian error rates with ‘Santa Rosa’.

| **Candidate** | **ME / SNPs (rate)** | **Earliest record** | **Recorded pedigree** | **Parent of Santa Rosa by the records?** |
|---|---|---|---|---|
| Simon | 155 / 238,212 (0.065%) | 1867; introduction to Europe (Hedrick, 1911) | Not available | Possible |
| Taiyo | 213 / 236,901 (0.090%) | 1969, naming | Chance seedling, found in Yamanashi, Japan | No |
| Angeleno | 151 / 233,523 (0.065%) | 1966 patent filing (Garabedian, 1967) | Open-pollinated seedling of 'Queen Ann’ (Garabedian, 1967) | No |
| Fortune | 52 / 212,363 (0.024%) | 1967 cross (Ramming & Tanner, 1993) | 'Laroda' (Gaviota × Santa Rosa) × 'B65-11' (Queen Ann × Late Santa Rosa) (Ramming & Tanner, 1993) | No |

Mendelian error (ME) rates are from Fig. 5.

We next compared the two ‘Santa Rosa’ haplotypes with nine reference assemblies representing four groups: ‘Simon’, ‘Anderson’s Early Red’, *P. cerasifera*, and Japanese plum cultivars (Fig. 6). Approximately 60% of each haplotype could be evaluated against all nine references. Regions most similar to ‘Simon’ were concentrated on one homologue of each chromosome: hap2 of chromosomes 1–4, 7, and 8, and hap1 of chromosomes 5 and 6. Across these eight homologues, 160.2 Mb was most similar to ‘Simon’, whereas only 5.4 Mb of the opposite homologues showed the same pattern. In contrast, the opposite homologues were mainly similar to ‘Anderson’s Early Red’ (78.7 Mb) and *P. cerasifera* (46.1 Mb).

**Fig. 6.**
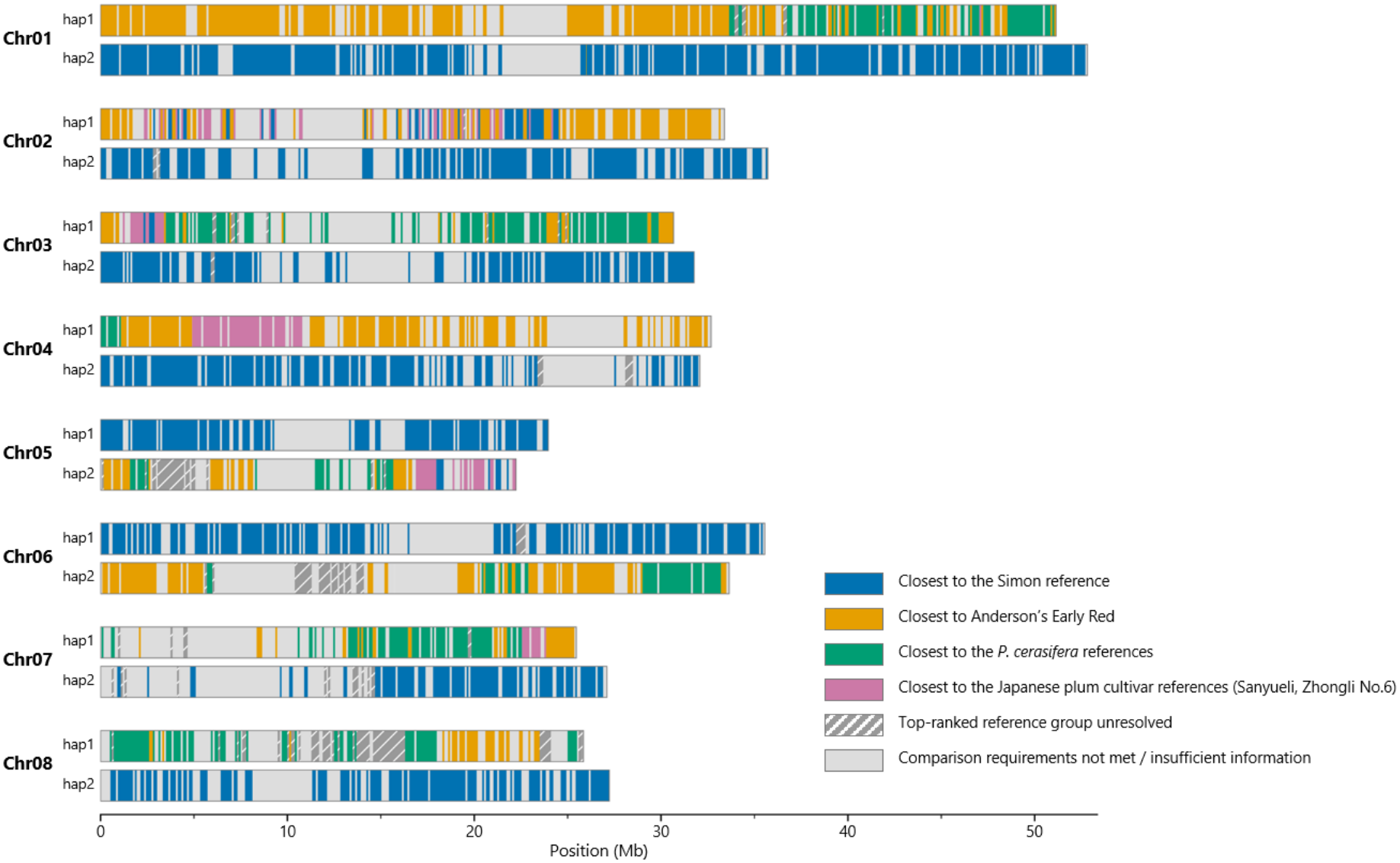
Sequence similarity of ‘Santa Rosa’ haplotypes to reference genomes. Colors represent reference groups showing the lowest sequence divergence in 100-kb windows along ‘Santa Rosa’ hap1 (upper) and hap2 (lower): ‘Simon’ (blue), ‘Anderson’s Early Red’ (orange), *P. cerasifera* (‘Myrobalan’ and ‘Atropurpurea’; green), and Japanese plum (‘Sanyueli’ and ‘Zhongli No. 6’; pink). Hatched grey indicates windows for which the closest reference group could not be resolved. Light grey indicates windows with insufficient alignment coverage. Unplaced sequences are excluded.

The Simon-like homologues shared long regions of nearly identical sequence with ‘Simon’, covering 130.9 Mb in total (Supplementary Fig. S10). These regions alternately matched the two ‘Simon’ haplotypes along each chromosome, consistent with meiotic recombination. In contrast, only 18 kb of the opposite homologues showed comparable similarity. These results suggest that ‘Simon’ was one parent of ‘Santa Rosa’.

### The *S*e haplotype of ‘Santa Rosa’ is shared with ‘Simon’

The *S* locus of ‘Santa Rosa’ contained *S*e on hap1 and *S*c on hap2, consistent with its reported *S*c*S*e genotype (Watari *et al*., 2007; Hedhly *et al*., 2023). One of the two ‘Simon’ haplotypes also carried *S*e, with *S-RNase* and *SFB* coding sequences identical to those of ‘Santa Rosa’ (Supplementary Figs. S11 and S12). The other ‘Simon’ haplotype carried an *S-RNase* most likely corresponding to *S*k. The similarity between ‘Santa Rosa’ and ‘Simon’ extended across the *S* locus and its flanking regions (Fig. 7). Within approximately 2 Mb of aligned sequence, only four substitutions were detected, together with 39 bp specific to ‘Santa Rosa’ and 1,562 bp specific to ‘Simon’, including a 1,549-bp indel. No other assembly showed comparable similarity to the *S*e locus of ‘Santa Rosa’.

**Fig. 7.**
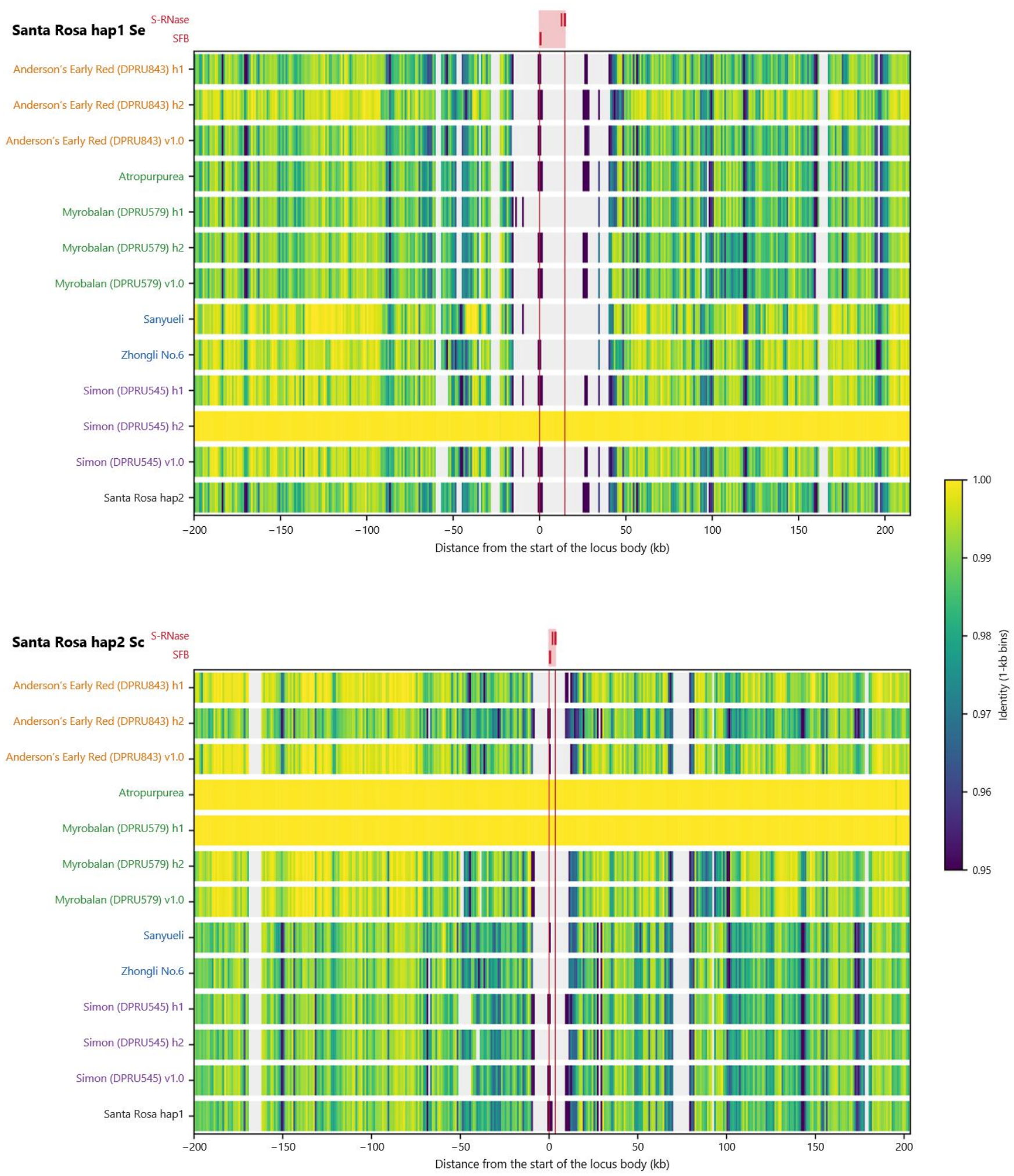
Sequence identity around the *S* locus. Sequence identity in 1-kb bins across the *S* locus (pink) and 200-kb flanking regions of ‘Santa Rosa’ *S*e (hap1; top) and *S*c (hap2; bottom). Red boxes indicate *S-RNase* and *SFB* exons. The loci lie on chromosome 6 at approximately 33.0 Mb in hap1 (*S*e) and 31.1 Mb in hap2 (*S*c). Positions are expressed in kb relative to the left boundary of each locus. Identity was calculated as matching bases divided by matching and mismatching bases in uniquely aligned positions, excluding insertions and deletions. Light grey indicates bins with fewer than 100 aligned bases. Values below 0.95 are shown in the darkest color. Rows labelled h1 and h2 represent haplotype-resolved contigs. Other rows represent assemblies generated in this study or published assemblies of ‘Atropurpurea’ (Li *et al*., 2025), ‘Sanyueli’ (Liu *et al*., 2020), and ‘Zhongli No. 6’ (Huang *et al*., 2021).

In contrast, the *S*c haplotype of ‘Santa Rosa’ was nearly identical to those of two *P. cerasifera* accessions. ‘Myrobalan’ hap1 and ‘Atropurpurea’ carried identical *S*c coding sequences and *S*-locus regions (3.5 kb), with only 15 and 13 substitutions, respectively, across approximately 2 Mb of aligned sequence. ‘Anderson’s Early Red’ carried neither *S*e nor *S*c, but instead had *S-RNase* sequences corresponding to *S*g and *S*h.

## Discussion

### ‘Simon’ may have been a parent of ‘Santa Rosa’

‘Santa Rosa’ has been described as a complex hybrid of several species, but its exact parentage is unknown (Howard, 1945; Karp, 2015). Our haplotype-resolved analysis suggests that ‘Simon’ was one of its parents. One homologue of each ‘Santa Rosa’ chromosome showed extensive sequence similarity to ‘Simon’ (Fig. 6), including 130.9 Mb of nearly identical regions that alternately matched its two haplotypes (Supplementary Fig. S10). This pattern is consistent with meiotic recombination in ‘Simon’. The *S*e haplotype associated with self-compatibility was also shared between ‘Santa Rosa’ and ‘Simon’, with nearly identical sequences extending approximately 2 Mb around the *S* locus (Fig. 7). These results suggest that ‘Santa Rosa’ inherited *S*e from a Simon-related lineage, which may also explain the origin of this haplotype in its descendants.

The other parent of ‘Santa Rosa’ remains unidentified and may already have been lost. The opposite homologues showed sequence similarity to both *P. cerasifera* and ‘Anderson’s Early Red’ (Fig. 6), and the *S*c haplotype was nearly identical to that of *P. cerasifera* (Fig. 7). Assuming maternal inheritance of organelle genomes in plum (Brettin *et al*., 2000), this parent would have been the seed parent and contributed the organelle lineage shared with Satsuma_US, ‘Sordum’, ‘Karali’ and several Chinese cultivars (Fig. 3). Together with the high heterozygosity of ‘Santa Rosa’ (Fig. 4), these findings suggest that the second parent may also have had an admixed genetic background, potentially involving *P. cerasifera*. ‘Anderson’s Early Red’ is unlikely to have been the direct parent because it shares neither *S* haplotype nor the organelle lineage of ‘Santa Rosa’ (Figs. 3 and 7).

### Complex genomic ancestry of Japanese plum cultivars

Our results suggest that the admixed genetic backgrounds of modern Japanese plum cultivars were shaped both before and during interspecific breeding in the USA. Satsuma_US, ‘Sordum’ and ‘Karali’ contained both the Simon-associated component, which was predominant in many Chinese cultivars, and another component that was not found alone in any accession (Fig. 2b). Because ‘Satsuma’ was selected from seedlings imported from Japan (Howard, 1945), the introduced materials may already have had an admixed genetic background. This component could represent genetic diversity within *P. salicina*, contributions from other species or earlier hybridization in East Asia. In contrast, the cerasifera-associated component was detected in ‘Santa Rosa’ and many later cultivars but not in these three cultivars (Fig. 2b), consistent with previous RAPD studies (Boonprakob *et al*., 2001; Boonprakob & Byrne, 2003).

The North American plum-associated component was negligible in ‘Santa Rosa’ and minor in other Japanese plum cultivars (Fig. 2b), although *P. americana* has been reported in the pedigrees of ‘Santa Rosa’ and other founding cultivars (Howard, 1945; Byrne, 1989). This agrees with previous RAPD results (Boonprakob & Byrne, 2003), although contributions from North American species cannot be excluded because of the limited sampling and the possibility of small introgressed regions. Interestingly, ‘Anderson’s Early Red’ and ‘Early Comet’, both registered as *P. americana*, showed genetic profiles dominated by the cerasifera-associated component (Fig. 2b). These findings suggest that some materials historically identified as North American plums may have been interspecific hybrids.

These results also highlight the distinction between taxonomic names and genomic ancestry. Although Japanese plum cultivars are generally referred to as *P. salicina*, ‘Santa Rosa’ has one set of homologues closely related to ‘Simon’ and another showing similarity to *P. cerasifera* and ‘Anderson’s Early Red’ (Fig. 6). Conversely, ‘Simon’, registered as *P. simonii*, was not clearly distinguished from Chinese *P. salicina* accessions in the population structure analysis (Fig. 2b). Our results highlight the importance of distinguishing reported species names from genomic ancestry when studying Japanese plum cultivars.

The haplotype-resolved genome of ‘Santa Rosa’ provides a reference for tracing genomic contributions, including the *S*e haplotype (Fig. 7), in its descendants and bud mutants (Ramming & Tanner, 1993; Farcuh *et al*., 2017). Given the widespread use of ‘Santa Rosa’ in plum cultivation and breeding worldwide, this genome will also be useful for investigating the genetic basis of cultivar diversity and somatic variation. Further genomic analyses of old cultivars from Japan and China, Burbank’s other introductions, and additional plum species will help clarify the origins of modern Japanese plum cultivars.

## Data availability

HiFi, Illumina whole-genome resequencing, RNA-seq, and GRAS-Di reads were deposited in the DDBJ databases under BioProject PRJDB46209. The generated genome assemblies (genome v1.0) and gene annotations (annotation a1) of ‘Santa Rosa’ hap1 and hap2, ‘Simon’, ‘Myrobalan’ and ‘Anderson’s Early Red’ were made available through the Genome Database for Rosaceae (https://www.rosaceae.org/).

## Acknowledgements

This work was supported by JSPS KAKENHI Grant nos 21KK0269 to SN and 24H00510 to SN and RT, JST BOOST Program Grant no JPMJBY24F7 to SN, USDA-ARS National Program 303 (NP 303) project number 2032-22000-017-000-D to TK, and Alexander von Humboldt Research Fellowship to JAC. We thank Korbinian Schneeberger and the Genome Centre at MPIPZ, Cologne, Germany for RNA sequencing support.

