## Supplementary Materials for "Genomic characterization of the interspecific ancestry of modern Japanese plum cultivars"

### Supplementary information

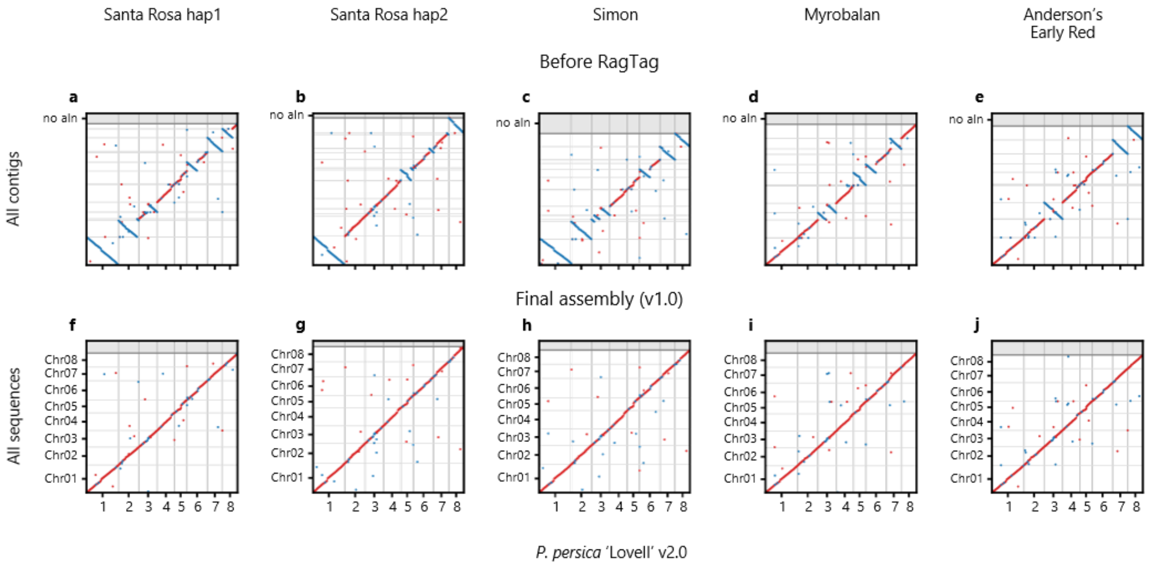


**Supplementary Fig. S1. Whole-genome alignments of the five assemblies to the peach reference genome.** Alignments of ‘Santa Rosa’ hap1 and hap2, ‘Simon’, ‘Myrobalan’, and ‘Anderson’s Early Red’ to the eight chromosomes of *P. persica* ‘Lovell’ v2.0 (horizontal axes). (**a–e**) Contigs before scaffolding (377, 91, 526, 349, and 400 contigs, respectively). (**f–j**) Final assemblies (251, 82, 242, 344, and 391 sequences). Red and blue lines indicate forward and reverse one-to-one alignments ≥ 1 kb, respectively. Grey bands indicate contigs without alignments (a–e) or unplaced sequences (f–j).

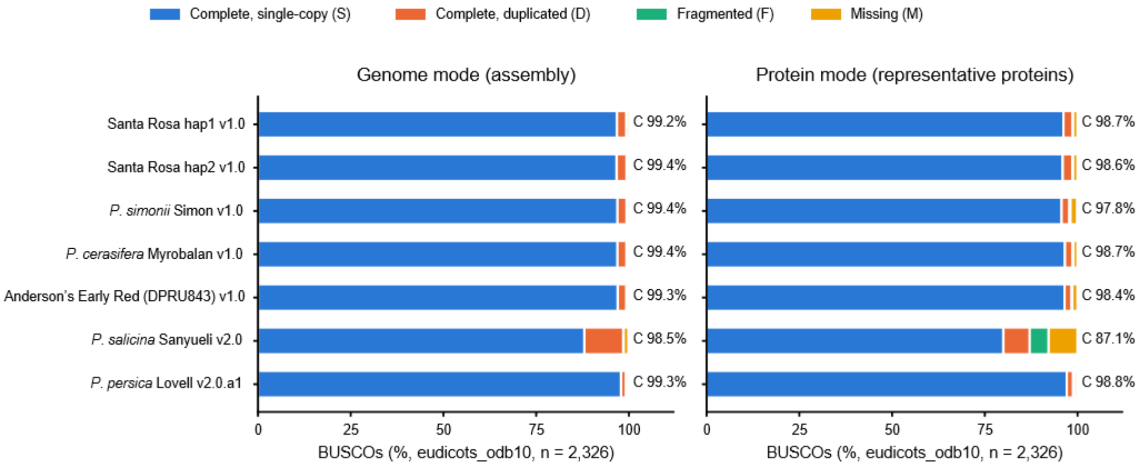


**Supplementary Fig. S2. BUSCO completeness of genome assemblies and gene annotations.** BUSCO results for the five assemblies of this study and two public genomes using the eudicotyledons_odb10 dataset (2,326 genes). Genome mode (left) and representative proteins (right). Bars indicate complete single-copy (S), complete duplicated (D), fragmented (F), and missing (M) genes. Numbers indicate total completeness (C = S + D).

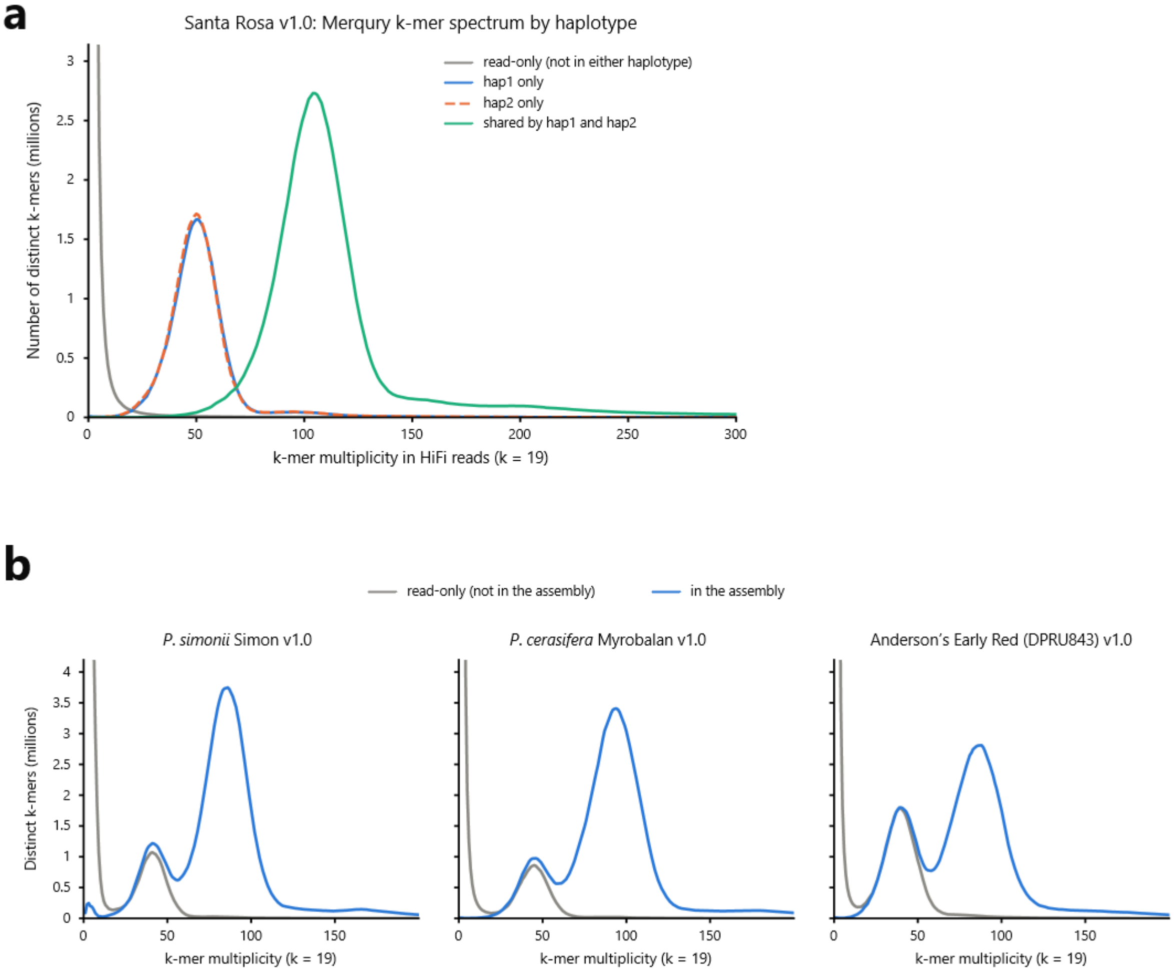


**Supplementary Fig. S3. *k*-mer spectra of the genome assemblies.** Distribution of distinct 19-mers by their multiplicity in HiFi reads. (**a**) ‘Santa Rosa’: *k*-mers found only in reads (grey), only in hap1 (blue), only in hap2 (orange, dashed), or in both haplotypes (green). (**b**) ‘Simon’, ‘Myrobalan’, and ‘Anderson’s Early Red’: *k*-mers found only in reads (grey) or in the assemblies (blue).

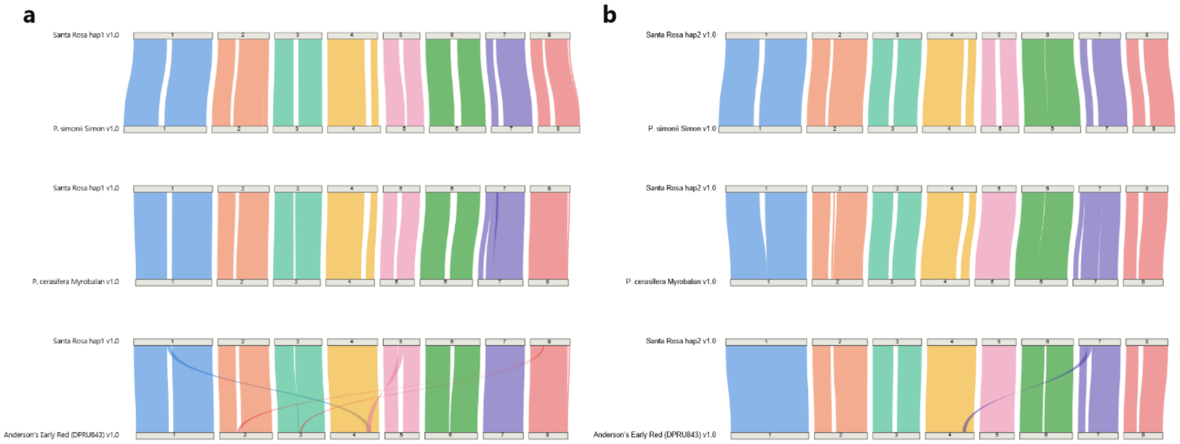


**Supplementary Fig. S4. Gene-order synteny between ‘Santa Rosa’ and three related accessions.** (**a**) ‘Santa Rosa’ hap1 and (**b**) hap2 (upper tracks) compared with ‘Simon’, ‘Myrobalan’, and ‘Anderson’s Early Red’ (lower tracks, from top to bottom). Ribbons indicate syntenic blocks of ≥30 genes, colored by ‘Santa Rosa’ chromosome.

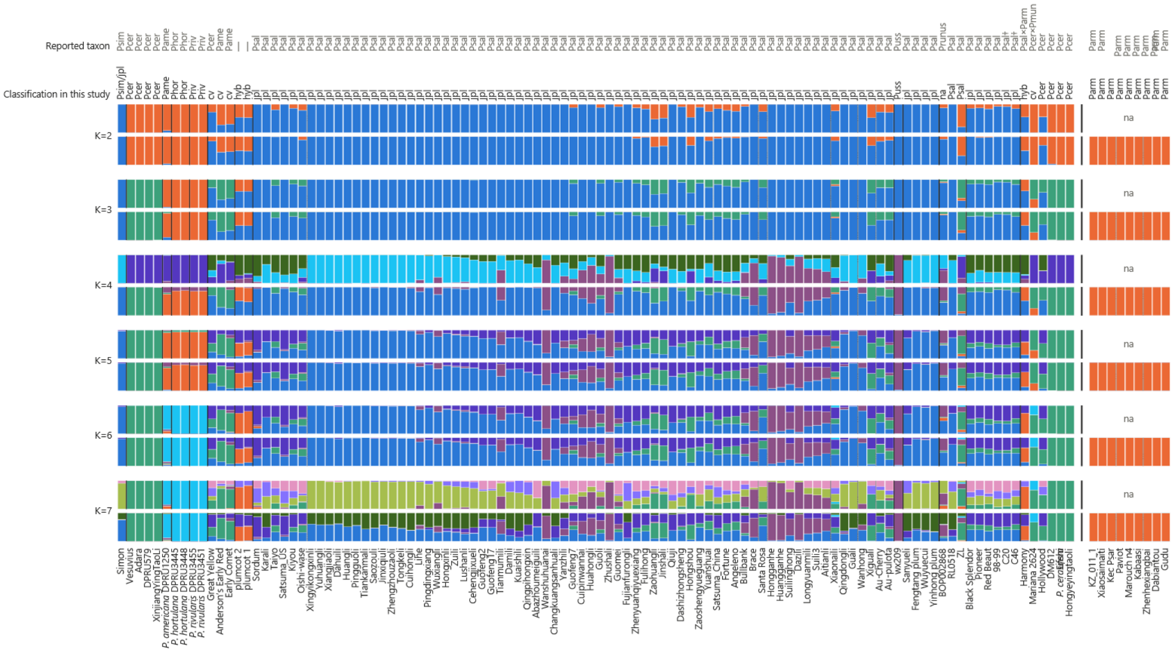


**Supplementary Fig. S5. Population structure with and without apricot references.** STRUCTURE membership coefficients ($Q$) at $K$ = 2–7 using the same 16,383 SNPs for 106 accessions excluding apricot (upper rows) and all 115 accessions (lower rows). The most frequent solution is shown for each analysis, with component colors matched between analyses based on the 106 shared accessions. Accession names and codes for reported taxa and classifications used in this study are shown below and above the bars, respectively (Supplementary Dataset 1).

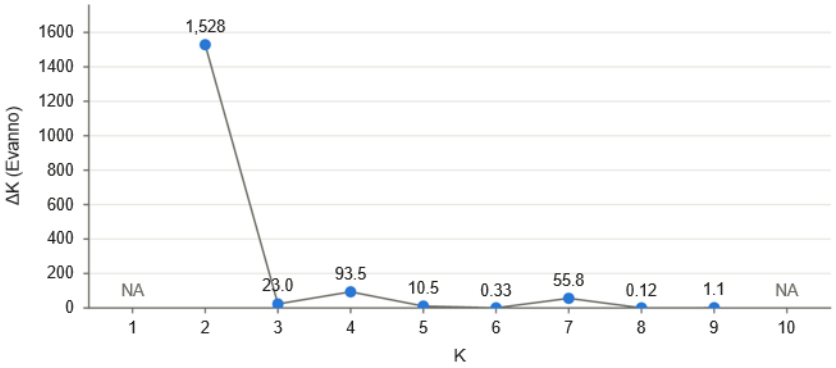


**Supplementary Fig. S6. $\Delta K$ of the STRUCTURE analysis.** $\Delta K$ (Evanno *et al.*, 2005) was calculated from five runs per $K$ for 115 accessions.

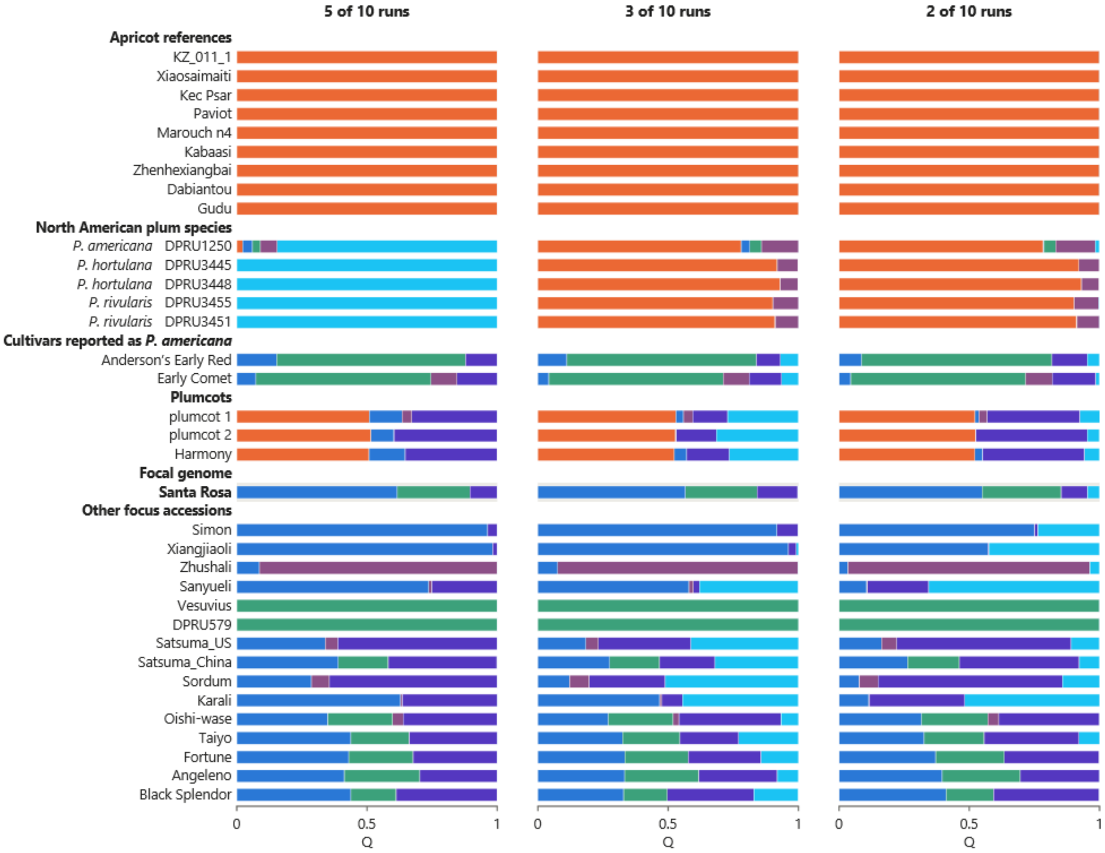


**Supplementary Fig. S7. Alternative STRUCTURE solutions at $K = 6$.** Mean membership coefficients ($Q$) for the 35 accessions shown in Fig. 2b, representing three solutions obtained in five, three, and two of ten runs, respectively. Runs were averaged within each solution. The left panel is identical to Fig. 2b, and component colors in the other panels were matched to the first solution. Only the first solution separates North American plum species (C6) from apricot references (C2).

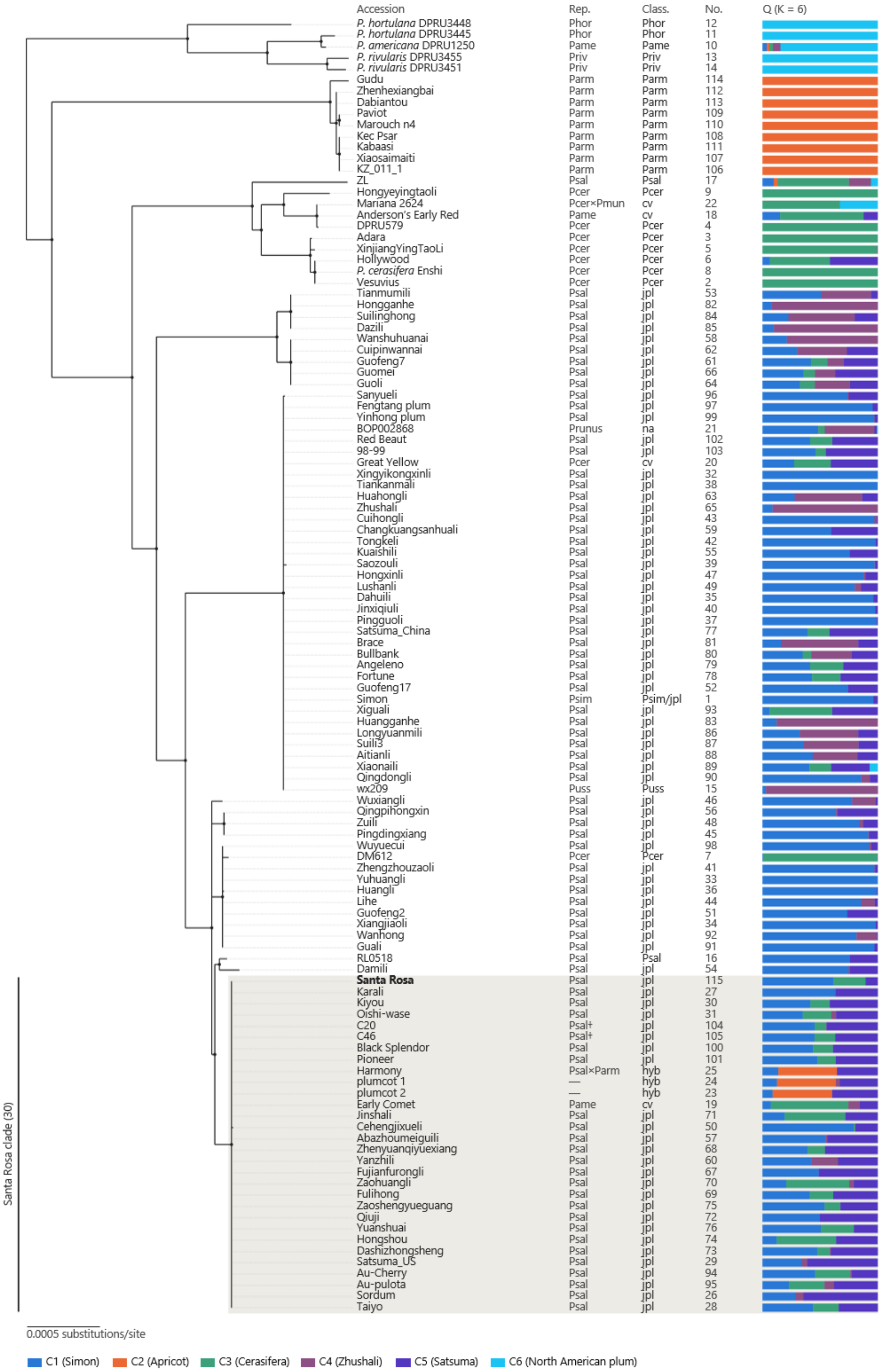



| Accession | Rep. | Class. | No. |
| --- | --- | --- | --- |
| *P. hortulana* DPRU3448 | Phor | Phor | 12 |
| *P. hortulana* DPRU3445 | Phor | Phor | 11 |
| *P. americana* DPRU1250 | Pame | Pame | 10 |
| *P. rivularis* DPRU3455 | Priv | Priv | 13 |
| *P. rivularis* DPRU3451 | Priv | Priv | 14 |
| Gudu | Parm | Parm | 114 |
| Zhenhexiangbai | Parm | Parm | 112 |
| Dabiantou | Parm | Parm | 113 |
| Paviot | Parm | Parm | 109 |
| Marouch n4 | Parm | Parm | 110 |
| Kec Psar | Parm | Parm | 108 |
| Kabaasi | Parm | Parm | 111 |
| Xiaosaimaiti | Parm | Parm | 107 |
| KZ_011_1 | Parm | Parm | 106 |
| ZL | Psal | Psal | 17 |
| Hongyeyingtaoli | Pcer | Pcer | 9 |
| Mariana 2624 | Pcer×Pmun | cv | 22 |
| Anderson's Early Red | Pame | cv | 18 |
| DPRU579 | Pcer | Pcer | 4 |
| Adara | Pcer | Pcer | 3 |
| XinjiangYingTaoLi | Pcer | Pcer | 5 |
| Hollywood | Pcer | Pcer | 6 |
| *P. cerasifera* Enshi | Pcer | Pcer | 8 |
| Vesuvius | Pcer | Pcer | 2 |
| Tianmumili | Psal | jpl | 53 |
| Hongganhe | Psal | jpl | 82 |
| Suilinghong | Psal | jpl | 84 |
| Dazili | Psal | jpl | 85 |
| Wanshuhuanai | Psal | jpl | 58 |
| Cuipinwannai | Psal | jpl | 62 |
| Guofeng7 | Psal | jpl | 61 |
| Guomei | Psal | jpl | 66 |
| Guoli | Psal | jpl | 64 |
| Sanyueli | Psal | jpl | 96 |
| Fengtang plum | Psal | jpl | 97 |
| Yinhong plum | Psal | jpl | 99 |
| BOP002868 | Prunus | na | 21 |
| Red Beaut | Psal | jpl | 102 |
| 98-99 | Psal | jpl | 103 |
| Great Yellow | Pcer | cv | 20 |
| Xingyikongxinli | Psal | jpl | 32 |
| Tiankanmali | Psal | jpl | 38 |
| Huahongli | Psal | jpl | 63 |
| Zhushali | Psal | jpl | 65 |
| Cuihongli | Psal | jpl | 43 |
| Changkuangsanhuali | Psal | jpl | 59 |
| Tongkeli | Psal | jpl | 42 |
| Kuaishili | Psal | jpl | 55 |
| Saozouli | Psal | jpl | 39 |
| Hongxinli | Psal | jpl | 47 |
| Lushanli | Psal | jpl | 49 |
| Dahuili | Psal | jpl | 35 |
| Jinxiqiuli | Psal | jpl | 40 |
| Pingguoli | Psal | jpl | 37 |
| Satsuma_China | Psal | jpl | 77 |
| Brace | Psal | jpl | 81 |
| Bullbank | Psal | jpl | 80 |
| Angeleno | Psal | jpl | 79 |
| Fortune | Psal | jpl | 78 |
| Guofeng17 | Psal | jpl | 52 |
| Simon | Psim | Psim/jpl | 1 |
| Xiguali | Psal | jpl | 93 |
| Huangganhe | Psal | jpl | 83 |
| Longyuanmili | Psal | jpl | 86 |
| Suili3 | Psal | jpl | 87 |
| Aitianli | Psal | jpl | 88 |
| Xiaonaili | Psal | jpl | 89 |
| Qingdongli | Psal | jpl | 90 |
| wx209 | Puss | Puss | 15 |
| Wuxiangli | Psal | jpl | 46 |
| Qingpihongxin | Psal | jpl | 56 |
| Zuili | Psal | jpl | 48 |
| Pingdingxiang | Psal | jpl | 45 |
| Wuyuecui | Psal | jpl | 98 |
| DM612 | Pcer | Pcer | 7 |
| Zhengzhouzaoli | Psal | jpl | 41 |
| Yuhuangli | Psal | jpl | 33 |
| Huangli | Psal | jpl | 36 |
| Lihe | Psal | jpl | 44 |
| Guofeng2 | Psal | jpl | 51 |
| Xiangjiaoli | Psal | jpl | 34 |
| Wanhong | Psal | jpl | 92 |
| Guali | Psal | jpl | 91 |
| RL0518 | Psal | Psal | 16 |
| Damili | Psal | jpl | 54 |
| **Santa Rosa** | Psal | jpl | 115 |
| Karali | Psal | jpl | 27 |
| Kiyou | Psal | jpl | 30 |
| Oishi-wase | Psal | jpl | 31 |
| C20 | Psal† | jpl | 104 |
| C46 | Psal† | jpl | 105 |
| Black Splendor | Psal | jpl | 100 |
| Pioneer | Psal | jpl | 101 |
| Harmony | Psal×Parm | hyb | 25 |
| plumcot 1 | — | hyb | 24 |
| plumcot 2 | — | hyb | 23 |
| Early Comet | Pame | cv | 19 |
| Jinshali | Psal | jpl | 71 |
| Cehengjixueli | Psal | jpl | 50 |
| Abazhoumeiguili | Psal | jpl | 57 |
| Zhenyuanqiyuexiang | Psal | jpl | 68 |
| Yanzhili | Psal | jpl | 60 |
| Fujianfurongli | Psal | jpl | 67 |
| Zaohuangli | Psal | jpl | 70 |
| Fulihong | Psal | jpl | 69 |
| Zaoshengyueguang | Psal | jpl | 75 |
| Qiuji | Psal | jpl | 72 |
| Yuanshuai | Psal | jpl | 76 |
| Hongshou | Psal | jpl | 74 |
| Dashizhongsheng | Psal | jpl | 73 |
| Satsuma_US | Psal | jpl | 29 |
| Au-Cherry | Psal | jpl | 94 |
| Au-pulota | Psal | jpl | 95 |
| Sordum | Psal | jpl | 26 |
| Taiyo | Psal | jpl | 28 |

**Supplementary Fig. S8. Chloroplast phylogeny with all accessions labelled.** The chloroplast tree shown in Fig. 3, with all 115 accessions named. Columns indicate reported taxon (Rep.), classification in this study (Class.), accession number in Supplementary Dataset 1 (No.), and STRUCTURE membership coefficients ($Q$) at $K = 6$. Tree construction and display are as in Fig. 3.

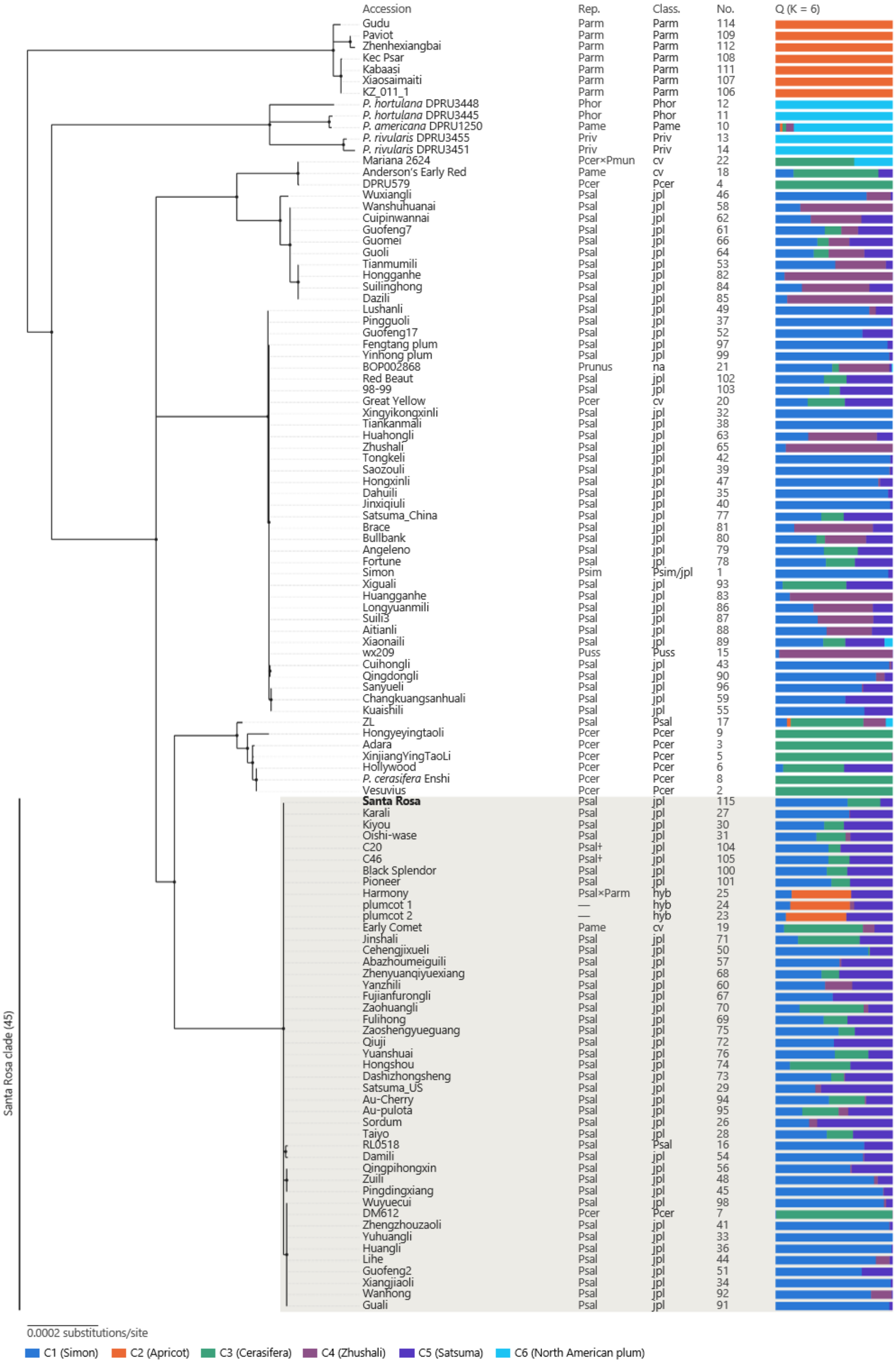



| Accession | Rep. | Class. | No. | Q (K = 6) |
|---|---|---|---|---|
| Gudu | Parm | Parm | 114 | |
| Paviot | Parm | Parm | 109 | |
| Zhenhexiangbai | Parm | Parm | 112 | |
| Kec Psar | Parm | Parm | 108 | |
| Kabaasi | Parm | Parm | 111 | |
| Xiaosaimaiti | Parm | Parm | 107 | |
| KZ_011_1 | Parm | Parm | 106 | |
| *P. hortulana* DPRU3448 | Phor | Phor | 12 | |
| *P. hortulana* DPRU3445 | Phor | Phor | 11 | |
| *P. americana* DPRU1250 | Pame | Pame | 10 | |
| *P. rivularis* DPRU3455 | Priv | Priv | 13 | |
| *P. rivularis* DPRU3451 | Priv | Priv | 14 | |
| Mariana 2624 | Pcer×Pmun | cv | 22 | |
| Anderson's Early Red | Pame | cv | 18 | |
| DPRU579 | Pcer | Pcer | 4 | |
| Wuxiangli | Psal | jpl | 46 | |
| Wanshuhuanai | Psal | jpl | 58 | |
| Cuipinwannai | Psal | jpl | 62 | |
| Guofeng7 | Psal | jpl | 61 | |
| Guomei | Psal | jpl | 66 | |
| Guoli | Psal | jpl | 64 | |
| Tianmumili | Psal | jpl | 53 | |
| Hongganhe | Psal | jpl | 82 | |
| Suilinghong | Psal | jpl | 84 | |
| Dazili | Psal | jpl | 85 | |
| Lushanli | Psal | jpl | 49 | |
| Pingguoli | Psal | jpl | 37 | |
| Guofeng17 | Psal | jpl | 52 | |
| Fengtang plum | Psal | jpl | 97 | |
| Yinhong plum | Psal | jpl | 99 | |
| BOP002868 | Prunus | na | 21 | |
| Red Beaut | Psal | jpl | 102 | |
| 98-99 | Psal | jpl | 103 | |
| Great Yellow | Pcer | cv | 20 | |
| Xingyikongxinli | Psal | jpl | 32 | |
| Tiankanmali | Psal | jpl | 38 | |
| Huahongli | Psal | jpl | 63 | |
| Zhushali | Psal | jpl | 65 | |
| Tongkeli | Psal | jpl | 42 | |
| Saozouli | Psal | jpl | 39 | |
| Hongxinli | Psal | jpl | 47 | |
| Dahuili | Psal | jpl | 35 | |
| Jinxiqiuli | Psal | jpl | 40 | |
| Satsuma_China | Psal | jpl | 77 | |
| Brace | Psal | jpl | 81 | |
| Bullbank | Psal | jpl | 80 | |
| Angeleno | Psal | jpl | 79 | |
| Fortune | Psal | jpl | 78 | |
| Simon | Psim | Psim/jpl | 1 | |
| Xiguali | Psal | jpl | 93 | |
| Huangganhe | Psal | jpl | 83 | |
| Longyuanmili | Psal | jpl | 86 | |
| Suili3 | Psal | jpl | 87 | |
| Aitianli | Psal | jpl | 88 | |
| Xiaonaili | Psal | jpl | 89 | |
| wx209 | Puss | Puss | 15 | |
| Cuihongli | Psal | jpl | 43 | |
| Qingdongli | Psal | jpl | 90 | |
| Sanyueli | Psal | jpl | 96 | |
| Changkuangsanhuali | Psal | jpl | 59 | |
| Kuaishili | Psal | jpl | 55 | |
| ZL | Psal | Psal | 17 | |
| Hongyeyingtaoli | Pcer | Pcer | 9 | |
| Adara | Pcer | Pcer | 3 | |
| XinjiangYingTaoLi | Pcer | Pcer | 5 | |
| Hollywood | Pcer | Pcer | 6 | |
| *P. cerasifera* Enshi | Pcer | Pcer | 8 | |
| Vesuvius | Pcer | Pcer | 2 | |
| **Santa Rosa** | Psal | jpl | 115 | |
| Karali | Psal | jpl | 27 | |
| Kiyou | Psal | jpl | 30 | |
| Oishi-wase | Psal | jpl | 31 | |
| C20 | Psal† | jpl | 104 | |
| C46 | Psal† | jpl | 105 | |
| Black Splendor | Psal | jpl | 100 | |
| Pioneer | Psal | jpl | 101 | |
| Harmony | Psal×Parm | hyb | 25 | |
| plumcot 1 | — | hyb | 24 | |
| plumcot 2 | — | hyb | 23 | |
| Early Comet | Pame | cv | 19 | |
| Jinshali | Psal | jpl | 71 | |
| Cehengjixueli | Psal | jpl | 50 | |
| Abazhoumeiguili | Psal | jpl | 57 | |
| Zhenyuanqiyuexiang | Psal | jpl | 68 | |
| Yanzhili | Psal | jpl | 60 | |
| Fujianfurongli | Psal | jpl | 67 | |
| Zaohuangli | Psal | jpl | 70 | |
| Fulihong | Psal | jpl | 69 | |
| Zaoshengyueguang | Psal | jpl | 75 | |
| Qiuji | Psal | jpl | 72 | |
| Yuanshuai | Psal | jpl | 76 | |
| Hongshou | Psal | jpl | 74 | |
| Dashizhongsheng | Psal | jpl | 73 | |
| Satsuma_US | Psal | jpl | 29 | |
| Au-Cherry | Psal | jpl | 94 | |
| Au-pulota | Psal | jpl | 95 | |
| Sordum | Psal | jpl | 26 | |
| Taiyo | Psal | jpl | 28 | |
| RL0518 | Psal | Psal | 16 | |
| Damili | Psal | jpl | 54 | |
| Qingpihongxin | Psal | jpl | 56 | |
| Zuili | Psal | jpl | 48 | |
| Pingdingxiang | Psal | jpl | 45 | |
| Wuyuecui | Psal | jpl | 98 | |
| DM612 | Pcer | Pcer | 7 | |
| Zhengzhouzaoli | Psal | jpl | 41 | |
| Yuhuangli | Psal | jpl | 33 | |
| Huangli | Psal | jpl | 36 | |
| Lihe | Psal | jpl | 44 | |
| Guofeng2 | Psal | jpl | 51 | |
| Xiangjiaoli | Psal | jpl | 34 | |
| Wanhong | Psal | jpl | 92 | |
| Guali | Psal | jpl | 91 | |

**Supplementary Fig. S9. Mitochondrial phylogeny with all accessions labelled.** The mitochondrial tree shown in Fig. 3, with 113 accessions, displayed as in Supplementary Fig. S8. Two apricot accessions with fewer than 80% usable sites were excluded.

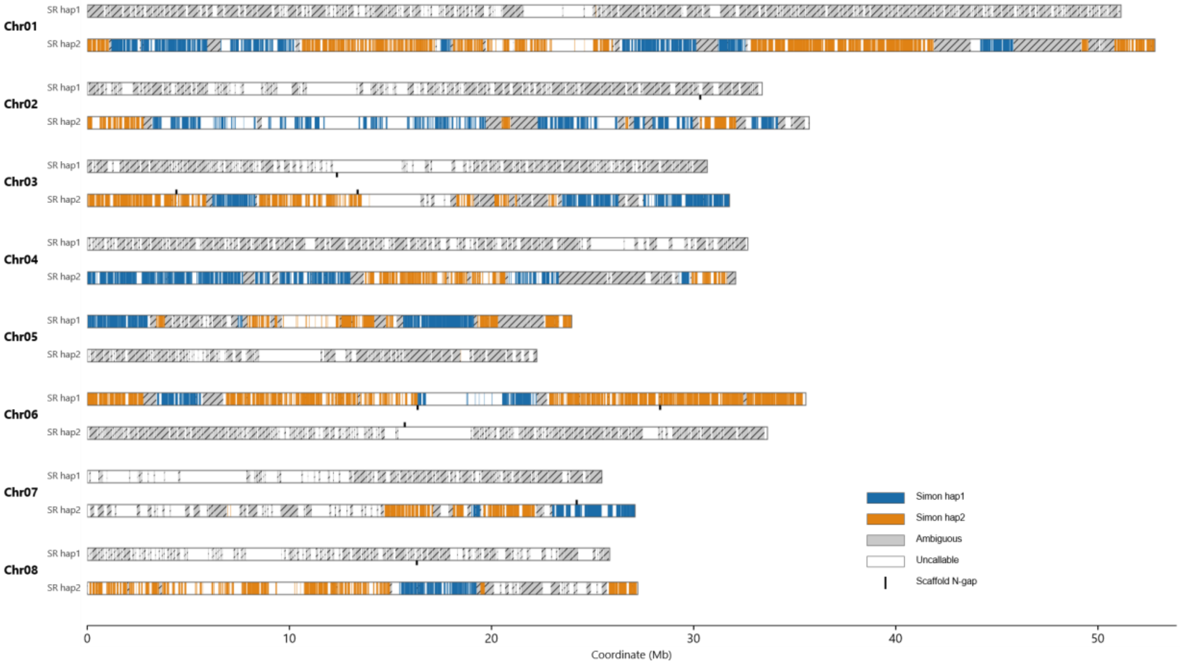



**Supplementary Fig. S10. Haplotype-level similarity between ‘Santa Rosa’ and ‘Simon’.** For chromosomes 1–8, the upper and lower bars represent hap1 and hap2 of ‘Santa Rosa’ (SR), respectively. Blue and orange indicate regions nearly identical to ‘Simon’ haplotype 1 or 2, respectively (divergence <0.001 and at least 0.002 lower than to the other haplotype); grey, regions aligned to both ‘Simon’ haplotypes but not meeting these criteria; white, regions not aligned to both haplotypes.

```
                       1                                                         60
Santa Rosa Se        1 ATGGGGATGTTGAAATCGTCAGTCGCTTTCCTTGTTCTTGCTTTTGCTTTCTTCCTGTGT 60
Santa Rosa Sc        1 ATGGCGATGTTGAAGTCGTCACCCACTTTCCTTGTTCTTGCTTTCGCTTTCTTCTTGTGT 60
Simon hap2           1 ATGGGGATGTTGAAATCGTCAGTCGCTTTCCTTGTTCTTGCTTTTGCTTTCTTCCTGTGT 60
                       **** ********* ******  * ******************* ********* *****

                       61                                                       120
Santa Rosa Se       61 TTCATTATGAGCACTGGTGATGGATCTTATGACTATTTTCAATTTGTGCAACAATGGCCA 120
Santa Rosa Sc       61 TTTATTATGAGCACTGGTGATGGATCTTATGACTATTTTCAATTTGTGCAACAGTGGCCA 120
Simon hap2          61 TTCATTATGAGCACTGGTGATGGATCTTATGACTATTTTCAATTTGTGCAACAATGGCCA 120
                       ** ************************************************** ******

                       121                                                      180
Santa Rosa Se      121 CCGACCAACTGTAAAGTTCGAACGAAA---TGCTCCAACCCCCGGCCATTACAAATCTTC 177
Santa Rosa Sc      121 CCGGCCACCTGCAGACTTAGCGGGAAATCTTGCTCCAAACCTCGG---CTACAAATCTTC 177
Simon hap2         121 CCGACCAACTGTAAAGTTCGAACGAAA---TGCTCCAACCCCCGGCCATTACAAATCTTC 177
                       *** *** *** * * ** *   ****   ******** ** ***    ***********

                       181                                                      240
Santa Rosa Se      178 ACCATTCATGGCCTATGGCCAAGTAATTATTCGAACCCAACGATGCCCAGTAATTGCAAT 237
Santa Rosa Sc      178 ACCATCCATGGTCTATGGCCAAGTAACTATTCAAACCCAAAGATTCCCAGTAATTGCAAG 237
Simon hap2         178 ACCATTCATGGCCTATGGCCAAGTAATTATTCGAACCCAACGATGCCCAGTAATTGCAAT 237
                       ***** ***** ************** ***** ******* *** **************

                       241                                                      300
Santa Rosa Se      238 GGGTCAAAATTTGAGGACAGGAAAGTGTCCCCTCAATTGCGATCCAAACTGAAGAGGTCT 297
Santa Rosa Sc      238 GGGGCGCTATTTGAGGCAAGGAAAGTGTACCCTCAGTTGCAATTGAACCTGAAGATATCT 297
Simon hap2         238 GGGTCAAAATTTGAGGACAGGAAAGTGTCCCCTCAATTGCGATCCAAACTGAAGAGGTCT 297
                       *** *   ********  ********** ****** **** **  ** *******  ***

                       301                                                      360
Santa Rosa Se      298 TGGCCCGACGTGGAAAGTGGCAATGATACAAAATTTTGGGAAGGCGAATGGAACAAACAC 357
Santa Rosa Sc      298 TGGCCGGACGTAAAAAGTGGCAACGAGACAAATTTTTGGCAAAGCGAATGGAACAAGCAT 357
Simon hap2         298 TGGCCCGACGTGGAAAGTGGCAATGATACAAAATTTTGGGAAGGCGAATGGAACAAACAC 357
                       ***** *****  ********** ** ***** ****** ** ************* **

                       361                                                      420
Santa Rosa Se      358 GGTACATGTTCCGAACAGACATTAAACCAAATGCAATACTTCGAGCGATCCCACTCAATG 417
Santa Rosa Sc      358 GGCACATGTTCTGAACGGACACTCAACCAAATGCAATACTTCGAGCGATCAGACGAAATG 417
Simon hap2         358 GGTACATGTTCCGAACAGACATTAAACCAAATGCAATACTTCGAGCGATCCCACTCAATG 417
                       ** ******** **** **** * **************************  **  ****

                       421                                                      480
Santa Rosa Se      418 TGGTACTCGTTCAATATTACAGAAATCCTTAGAAACGCTTCAATCGTACCAAGTGCGACA 477
Santa Rosa Sc      418 TGGAACTCGTACAATATTACAGAGATCCTTAAAAATGCTTCAATCGTACCACATCCGACA 477
Simon hap2         418 TGGTACTCGTTCAATATTACAGAAATCCTTAGAAACGCTTCAATCGTACCAAGTGCGACA 477
                       *** ****** ************ ******* *** ***************  * *****

                       481                                                      540
Santa Rosa Se      478 CAAACATGGACCTACTCCGACATAGTATCAGCCATTAAAACTGCAACTCAAAGAACACCC 537
Santa Rosa Sc      478 CAAACATGGAAGTACGCGGACATAGAATTACCCATTAAAACAGCAACTAAAAGAACACCC 537
Simon hap2         478 CAAACATGGACCTACTCCGACATAGTATCAGCCATTAAAACTGCAACTCAAAGAACACCC 537
                       **********  *** * ******* ** * ********** ****** ***********

                       541                                                      600
Santa Rosa Se      538 CTCCTTCGTTGCAAACCTCAGCCTAAGACTAAGAGCCAGACGAAGTCTCAGCCTAAGAGC 597
Santa Rosa Sc      538 GTCCTTCGTTGCAAACGTGATCCA---------GCACAGAATAAGACCGGGCCAAAGACT 588
Simon hap2         538 CTCCTTCGTTGCAAACCTCAGCCTAAGACTAAGAGCCAGACGAAGTCTCAGCCTAAGAGC 597
                        *************** * * **             ****  *** *   *** ****

                       601                                                      660
Santa Rosa Se      598 CAGGCGAACTCTCTGCTGTTACATGAAGTGGTATTGTGTTATGGATATAATGCGTTAAAG 657
Santa Rosa Sc      589 CAG------------TTGTTATATGAAGTGGTATTTTGTTATGATTATCATGCAAAAAGG 636
Simon hap2         598 CAGGCGAACTCTCTGCTGTTACATGAAGTGGTATTGTGTTATGGATATAATGCGTTAAAG 657
                       ***             ***** ************* *******  *** ****   ** *

                       661                                                      720
Santa Rosa Se      658 CTGATTGACTGTAATCGAACATCAGGATGCGGAAATCAACAATCCATCTTGTTTCAAAGC 717
Santa Rosa Sc      637 CAAATTGACTGTAACCGAACAGAA---TGTTGGAATAAAGTGGACATCAAGTTTCAC--- 690
Simon hap2         658 CTGATTGACTGTAATCGAACATCAGGATGCGGAAATCAACAATCCATCTTGTTTCAAAGC 717
                       *  *********** ******  *   **  * *** **     ****  ******

                       721 723
Santa Rosa Se      718 TAG 720
Santa Rosa Sc      691 TAA 693
Simon hap2         718 TAG 720
                       **
```

**Supplementary Fig. S11. Alignment of *S-RNase* coding sequences.** Codon-based alignment of the complete *S-RNase* coding sequences from ‘Santa Rosa’ (*S*e and *S*c) and ‘Simon’ (haplotype h2). Asterisks indicate identical bases across all three sequences, and grey shading indicates bases shared by ‘Santa Rosa’ *S*e and ‘Simon’.

```
                    1                                                         60
Santa Rosa Se     1 ATGACATTCACACCACGTAAGAAAAAAATCTTGATCGACATCCTAGCAAGACTACCTGCA 60
Santa Rosa Sc     1 ATGACTGTCAGACTACGTAAGAAAGAAATCTTAATCGACATCCTAGTAAGATTACCTGCA 60
Simon hap2        1 ATGACATTCACACCACGTAAGAAAAAAATCTTGATCGACATCCTAGCAAGACTACCTGCA 60
                    *****  *** ** ********** ******* ************* **** ********

                    61                                                       120
Santa Rosa Se    61 AAATCCCTCGTTCGGTTTCTTTGTACATGCAAGTCATGGAGTGATTTGATTGGCAGCTCG 120
Santa Rosa Sc    61 AAATCCCTCGTTCGGTTTCTGTGTACAAGCAAGTCTTGGAGTGATTTGATTGGCAGCTCG 120
Simon hap2       61 AAATCCCTCGTTCGGTTTCTTTGTACATGCAAGTCATGGAGTGATTTGATTGGCAGCTCG 120
                    ******************** ****** ******* ************************

                    121                                                      180
Santa Rosa Se   121 AGTTTTGTCAGCACACACCTCCATAGGAATGTCACAAAACATGCCCATGTCTATATGCTC 180
Santa Rosa Sc   121 AGTTTTGTTAGCACACACCTTCATAGAAATGACACAATACATGCCCACGTCTATCTACTT 180
Simon hap2      121 AGTTTTGTCAGCACACACCTCCATAGGAATGTCACAAAACATGCCCATGTCTATATGCTC 180
                    ******** *********** ***** **** ***** ********* ****** * **

                    181                                                      240
Santa Rosa Se   181 TGCCTCCACCACCCAAATTTTGAACGTCATAACGACACTGATGACCCATATGACATAGAA 240
Santa Rosa Sc   181 TGCCTCCACCCCTCAAATTTTGAATGGGCGGTCGATCCTGATGACCCATATGTTAAACAA 240
Simon hap2      181 TGCCTCCACCACCCAAATTTTGAACGTCATAACGACACTGATGACCCATATGACATAGAA 240
                    ********** * *********** *      ***  ***************  * * **

                    241                                                      300
Santa Rosa Se   241 GAACTTCAGTGGTCACTTTTTTCCAATGAAACGTTCGAGCAGTTCTCCAAGTTAAGCCAT 300
Santa Rosa Sc   241 GAACTTCAATGGTCTCTTTTCTCCAATGAAACATTTGAGAAGTGCTTTGAGTTAAGACAC 300
Simon hap2      241 GAACTTCAGTGGTCACTTTTTTCCAATGAAACGTTCGAGCAGTTCTCCAAGTTAAGCCAT 300
                    ******** ***** ***** *********** ** *** *** **   ******* **

                    301                                                      360
Santa Rosa Se   301 CCCTTAGGAAGCACAGAACATTATGGGGTATATGGTTCAAGCAATGGTTTAGTTTGCATT 360
Santa Rosa Sc   301 CCCTTAGGGAGCACAGAACATTATGGAATATATGGTTCAAGCAATGGCTTAGTTTGCATT 360
Simon hap2      301 CCCTTAGGAAGCACAGAACATTATGGGGTATATGGTTCAAGCAATGGTTTAGTTTGCATT 360
                    ******** *****************  ******************* ************

                    361                                                      420
Santa Rosa Se   361 TCGGATGAGATATTGAATTTCGATAGTCCTATACACATATGGAACCCATCAATTAGTAAA 420
Santa Rosa Sc   361 TCGGATGAGATATTGAATTTCGATAGTCCTATACACATATGGAATCCATCGATCAGGAAA 420
Simon hap2      361 TCGGATGAGATATTGAATTTCGATAGTCCTATACACATATGGAACCCATCAATTAGTAAA 420
                    ******************************************** ***** ** ** ***

                    421                                                      480
Santa Rosa Se   421 TTTAGGACCCCTCCAATGAGCACCAACATTAACCTTAAATTTGCCTATGTTGCTCTCCAA 480
Santa Rosa Sc   421 TTTAGGACCCCTCCAATGAGCACCAACATTAACATTAAATATAGCTATGTTGCTCTCCAA 480
Simon hap2      421 TTTAGGACCCCTCCAATGAGCACCAACATTAACCTTAAATTTGCCTATGTTGCTCTCCAA 480
                    ********************************* ****** *  ****************

                    481                                                      540
Santa Rosa Se   481 TTCGGGTTCCACCCTGGGGTTAATGACTACAAGGCTGTAAGAATGATGCGTACCAACAAA 540
Santa Rosa Sc   481 TTCGGGTTCCACCCCCGGGTTAATGACTACAAGATTATAAGAATGATGCGTACCAACAAA 540
Simon hap2      481 TTCGGGTTCCACCCTGGGGTTAATGACTACAAGGCTGTAAGAATGATGCGTACCAACAAA 540
                    **************  *****************  * ***********************

                    541                                                      600
Santa Rosa Se   541 GATGCTTTCGCGGTTGAGGTTTATAGTCTTCAAACAGACTCTTGGAAGATGATTGAAGCA 600
Santa Rosa Sc   541 GATGCCTTCACCGTTGAGGTTTATAGTCTTGGAACAGACTCTTGGAAGATGATTGAAGCA 600
Simon hap2      541 GATGCTTTCGCGGTTGAGGTTTATAGTCTTCAAACAGACTCTTGGAAGATGATTGAAGCA 600
                    ***** *** * ******************  ****************************

                    601                                                      660
Santa Rosa Se   601 ATTCCTCCTTGGTTAAAATGCACTTGGAAACATCATCAGGGTACATTTTTTAACGGAGTA 660
Santa Rosa Sc   601 ATCCCGCCCTGGTTAAAATGCACTTGGCAGCATCAAATGGGTACATTTTCTAATGGTGTA 660
Simon hap2      601 ATTCCTCCTTGGTTAAAATGCACTTGGAAACATCATCAGGGTACATTTTTTAACGGAGTA 660
                    ** ** ** ****************** * *****   *********** *** ** ***

                    661                                                      720
Santa Rosa Se   661 GCATATCACATCATCGAGAAAGGTCCTCTATTCAGCATTATGTCATTCGATTCAGGCAGT 720
Santa Rosa Sc   661 GCATACCACATCATTCAGAAAGGTCCTATATTCAGCGTTATCTCATTCGATTCAGACAGT 720
Simon hap2      661 GCATATCACATCATCGAGAAAGGTCCTCTATTCAGCATTATGTCATTCGATTCAGGCAGT 720
                    ***** ********  *********** ******** **** ************* ****

                    721                                                      780
Santa Rosa Se   721 GAAGAATTCAAAGAATTCATAGCACCAGATGCCATTTGCAGTCCATCTGACTTATGTATT 780
Santa Rosa Sc   721 GAAGAATTCCAAGAATTCATAGCACCAGATGCCATTTGCAGTTCATGGGGGTTATGTATC 780
Simon hap2      721 GAAGAATTCAAAGAATTCATAGCACCAGATGCCATTTGCAGTCCATCTGACTTATGTATT 780
                    ********* ******************************** ***  *  ********

                    781                                                      840
Santa Rosa Se   781 GACGTTTACAAGGAACAAATTTGCTTGCTTCTTATGTTTTATTCTTGT---GAGGAGGGC 837
Santa Rosa Sc   781 AACGTTTACAAGGAACAAATTTGCTTGCTTTTTAGATTTTATGGTTGTGAGGAGGAGGGC 840
Simon hap2      781 GACGTTTACAAGGAACAAATTTGCTTGCTTCTTATGTTTTATTCTTGT---GAGGAGGGC 837
                     ***************************** ***  ******  ****   *********

                    841                                                      900
Santa Rosa Se   838 ATGGAAAAAATTGACTTATGGGTTCTGCAAGAAAACCGGTGGAAACAATTGTGTCCTTTT 897
Santa Rosa Sc   841 ATGGAACAAGTTGACTTCTGGGTTCTACAAGAAAAACGATGGAACCAATTGTGTCCTTTT 900
Simon hap2      838 ATGGAAAAAATTGACTTATGGGTTCTGCAAGAAAACCGGTGGAAACAATTGTGTCCTTTT 897
                    ****** ** ******* ******** ******** ** ***** ***************

                    901                                                      960
Santa Rosa Se   898 ATTTATCCTTCGGATTATTATTATCGTACAATCGGGATTAGTATAGATAGTAAAATCTTA 957
Santa Rosa Sc   901 ATTTATCCTCGGAGC---TGTTATCGTATAATGGGGATTAGTATAAATAATGAACTCATA 957
Simon hap2      898 ATTTATCCTTCGGATTATTATTATCGTACAATCGGGATTAGTATAGATAGTAAAATCTTA 957
                    *********  *      * ******** *** ************ *** * ** ** **

                    961                                                     1020
Santa Rosa Se   958 ATGCTAAGAGCAGATCACATTAGGGGCATATTAGATATGCATTTGTGTGATTGCGAATCC 1017
Santa Rosa Sc   958 TTGCAAAAACGAGATCTCAATAAGGGCGTAGCTTATCTATATCTCTGTAATTACAAATCC 1017
Simon hap2      958 ATGCTAAGAGCAGATCACATTAGGGGCATATTAGATATGCATTTGTGTGATTGCGAATCC 1017
                     *** ** *  ***** ** ** **** **    ** *  ** * *** *** * *****

                    1021                                                    1080
Santa Rosa Se  1018 AAGAAAGTTCTTGAAACAGGAATTAAGTTGGCCACCGTGAAATATGGCGAAATCGAATTC 1077
Santa Rosa Sc  1018 AAGCAAGTTCTTGAAACAGGAATTACGTTGGCTATCGTGACATATGACGATATCGAATTC 1077
Simon hap2     1018 AAGAAAGTTCTTGAAACAGGAATTAAGTTGGCCACCGTGAAATATGGCGAAATCGAATTC 1077
                    *** ********************* ****** * ***** ***** *** *********

                    1081                                           1131
Santa Rosa Se  1078 TTGTTTTCAATTACTTACATAGAAAGTTTGGTTTTACTCAATCATTCTTAA 1128
Santa Rosa Sc  1078 TTGTTTTCAATTACTTACATACAAAGCTTGGTTTTGCTAAATAATTATTAA 1128
Simon hap2     1078 TTGTTTTCAATTACTTACATAGAAAGTTTGGTTTTACTCAATCATTCTTAA 1128
                    ********************* **** ******** ** *** *** ****
```

**Supplementary Fig. S12. Alignment of *SFB* coding sequences.** Sequences, alignment, and symbols are as described in Supplementary Fig. S11.

**Supplementary Table S1. Additional assembly and annotation statistics.**

| Metric | 'Santa Rosa' hap1 | 'Santa Rosa' hap2 | *P. simonii* 'Simon' | *P. cerasifera* 'Myrobalan' | 'Anderson’s Early Red' (DPRU843) | *P. salicina* 'Sanyueli’ (Liu et al, 2020) | *P. persica* 'Lovell’ (Verde et al, 2017) |
| --- | --- | --- | --- | --- | --- | --- | --- |
| Longest sequence (Mb) | 51.15 | 52.82 | 53.62 | 49.51 | 50.75 | 54.53 | 47.85 |
| Scaffold L50 | 4 | 4 | 4 | 4 | 4 | 4 | 4 |
| N bases (bp) | 500 | 400 | 500 | 300 | 100 | 19,700 | 2,772,453 |
| Unplaced sequences | 243 | 74 | 234 | 336 | 383 | 67 | 183 |
| mRNAs (isoforms) | 34,554 | 35,223 | 29,871 | 32,647 | 32,631 | 24,448 | 47,089 |
| Isoforms per gene (mean) | 1.25 | 1.24 | 1.28 | 1.25 | 1.25 | 1.00 | 1.75 |
| Genes with a representative protein | 27,710 | 28,467 | 23,307 | 26,032 | 26,183 | 24,338 | 26,873 |
| Median representative protein length (aa) | 325 | 316 | 358 | 335 | 331 | 318 | 344 |
| Median representative CDS length (bp) | 978 | 951 | 1,077 | 1,008 | 996 | 957 | 1,035 |
| Exons per representative mRNA (mean) | 4.57 | 4.49 | 5.17 | 4.72 | 4.69 | 5.19 | 5.19 |
| Complete representative CDS (%) | 99.98 | 99.98 | 100.00 | 99.98 | 99.98 | 99.69 | 98.49 |
| LTR retrotransposons (%) | 25.93 | 28.33 | 30.30 | 25.89 | 29.43 | n/a | n/a |
| DNA transposons, including MITEs (%)[1] | 6.95 | 6.93 | 7.70 | 7.82 | 7.73 | n/a | n/a |
| Unclassified repeats (%) | 17.85 | 15.58 | 16.75 | 19.76 | 16.37 | n/a | n/a |

Definitions and abbreviations are as in Table 1. [1] DNA transposons include MITEs but exclude Helitrons.
